# Targeting MDM2 and Thymidylate Synthesis Suppresses Neurofibromatosis Type 1 Premalignant Peripheral Nerve Sheath Tumors in Human and Murine Preclinical Models

**DOI:** 10.64898/2026.12.03.770819

**Authors:** Garrett M. Draper, Daniel J. Panken, Alex T. Larsson, Taylor A. Gatesman, Christopher M. Stehn, Sophia Detuncq, Wendy A. Hudson, Zachary J. Seeman, Sameer Agnihotri, Kyle B. Williams, Nancy Ratner, David A. Largaespada

**Affiliations:** Department of Pediatrics, Masonic Cancer Center, University of Minnesota Twin Cities, Minneapolis, MN, USA; Department of Genetics, Cell Biology and Development, University of Minnesota Twin Cities, Minneapolis, MN, USA; Department of Neurological Surgery, University of Pittsburgh School of Medicine, Pittsburgh, PA, USA; Division of Experimental Hematology and Cancer Biology, Department of Pediatrics, Cincinnati Children’s Hospital, University of Cincinnati College of Medicine, Cincinnati, OH, USA

## Abstract

Atypical neurofibromatous neoplasms of uncertain biological potential (ANNUBPs) represent a critical premalignant stage in Neurofibromatosis type 1 (NF1) associated peripheral nerve sheath tumors, characterized by co-deletion of *CDKN2A* and *CDKN2B* in *NF1-*deficient Schwann cells and a high propensity to transform into life-threatening malignant peripheral nerve sheath tumors (MPNST). To overcome the limitations of current immunocompetent ANNUBP models, we generated a syngeneic murine platform using inducible CRISPR-Cas9 co-deletion of *Cdkn2a/b* in primary *Nf1*-deficient Schwann cells, complemented by gene-edited human induced pluripotent stem cell (iPSC)-derived Schwann cells. Syngeneic allograft tumors and cross-species multi-omic profiling demonstrated that *CDKN2A/B* loss drives pro-migratory phenotypes, microenvironmental remodeling, and *in vivo* reactivation of E2F and MYC cell-cycle programs alongside a conserved disruption of pyrimidine and one-carbon metabolism. Integrated metabolomic analysis and nucleoside rescue assays identified a rate-limiting dependency on *de novo* thymidylate synthesis in ANNUBP model cells, where direct inhibition of thymidylate synthase selectively triggered replication fork stalling, DNA damage, and apoptosis. Additional drug screening uncovered selective sensitivities to MDM2 inhibition and antifolates. Crucially, combining the MEK inhibitor mirdametinib with methotrexate or the MDM2 inhibitor navtemadlin yielded potent cytotoxicity *in* vitro, while mirdametinib combined with methotrexate significantly prolonged survival *in* vivo. Overall, our findings describe the functional consequences of *CDKN2A/B* loss in premalignant peripheral nerve sheath tumors, nominating MEK-directed rational combinations and metabolic pathway inhibition as clinically relevant approaches for therapeutic intervention in NF1-associated ANNUBPs.

**STATEMENT OF SIGNIFICANCE:** Cross-species modeling reveals that *CDKN2A/B* loss in *NF1*-deficient Schwann cells creates targetable metabolic vulnerabilities. Combining MEK inhibition with methotrexate significantly prolongs survival, establishing a framework for therapeutic intervention in NF1-ANNUBPs.

## INTRODUCTION

Neurofibromatosis type 1 (NF1) is the most common genetic cancer predisposition syndrome affecting approximately 1 in every 3000 live births globally (1,2). NF1 results from inheritance of a single loss of function mutant allele of the *NF1* gene located on chromosome 17q11.2 (3,4). These loss of function alleles can arise *de novo* and lead to a mosaic disease presentation in specific body locations or be inherited from one parent leading to whole-body *NF1* haploinsufficiency. Somatic inactivation of the remaining wild-type *NF1* allele leading to complete loss of neurofibromin, a key negative regulator of RAS signaling encoded by *NF1*, is required for the development of a variety of benign and malignant tumors, while some disease manifestations are thought to arise from haploinsufficiency (1,5,6). Neurofibromas are common tumors in NF1 patients which can occur along any peripheral nerve in the body and although benign, are a significant source of pain and disfigurement for patients (7–9). Moreover, plexiform neurofibromas, usually affecting deep nerves and harboring biallelic loss of *NF1*, may progress towards premalignant and malignant states through a series of step-wise histopathological and genetic mechanisms (10,11). To delineate lesions that are pathologically distinct from benign plexiform neurofibromas, a clinical consensus established criteria for atypical neurofibromas (ANFs) which were refined to define atypical neurofibromatous neoplasms of uncertain biological potential (ANNUBPs) based on the presence of at least two atypical features including nuclear atypia, hypercellularity, loss of fascicular architecture, and elevated mitotic activity (11,12). Because ANNUBPs usually display biallelic loss of the *CDKN2A* and *CDKN2B* tumor suppressor loci, the observation of one, or both, of these genetic alterations in a tumor is now considered sufficient for a diagnosis of these premalignant tumors (13). ANNUBPs are of great clinical concern due to their propensity to transform into life-threatening malignant peripheral nerve sheath tumors (MPNST) for which there is currently no curative treatment.

The prevention and treatment of ANNUBP prior to malignant transformation has been given little attention in part due to a lack of scalable, genetically tractable preclinical models. Upon initial detection, ANNUBPs are usually biopsied, then partially or completely resected. However, in unresectable cases ANNUBPs are usually monitored until they become more clinically concerning where they may be treated using radiation or chemotherapy (13). These cases represent a gap in treatment where patients have no disease specific treatment to aid in preventing further malignant transformation. There are currently limited ANF/ANNUBP models to address this gap such as induced pluripotent stem cell (iPSC) derived Schwann cells harboring *NF1* and *CDKN2A* loss (14), and only two genetically engineered mouse models replicating human ANF tumors have been described (15,16). Both models incorporated loss of *Nf1* and *Cdkn2a* in Schwann lineage cells leading to the development of atypical neurofibroma-like tumors. These models were instrumental in demonstrating the effects of *Cdkn2a* loss in neurofibromas; however, they can take months or years to generate mice containing all necessary tumor-related alleles, and upwards of six months after birth for mice to harbor ANF tumors. Critically, no relevant preclinical drug studies were performed in these models to investigate any targetable sensitivities specific to ANF/ANNUBP which could be pivotal in preventing tumor evolution to MPNST.

To address these limitations, we developed a rapid, syngeneic, immunocompetent murine model of ANNUBP utilizing inducible CRISPR-Cas9 deletion of *Cdkn2a/b* in *Nf1*-deficient Schwann cells, complemented by a human iPSC-derived Schwann cell platform. By integrating transcriptomic, metabolomic, and high-throughput drug synergy profiling across mouse and human models, we identify selective sensitivity to MDM2 inhibition (navtemadlin) and direct metabolic dependence on *de novo* thymidylate synthesis via methotrexate and thymidylate synthase targeting. These findings establish a scalable cross-species platform for ANNUBP functional genomics and unveil therapeutic strategies to intercept premalignant peripheral nerve sheath tumor evolution.

## MATERIALS & METHODS

### Mice breeding

All mouse work was carried out under the University of Minnesota Institutional Animal Care and Use Committee (IACUC) guidelines. The mouse strains used in this study are previously described and are available through Jax Labs numbers 002646 (*Nf1* null); 017640 (*Nf1*-flx); 012929 (*Dhh-cre*); 026175 (*R26-LSL-Cas9-eGFP*). Triple and quadruple transgenic animals were generated through crosses shown in Figure 1A.

**Figure 1:**
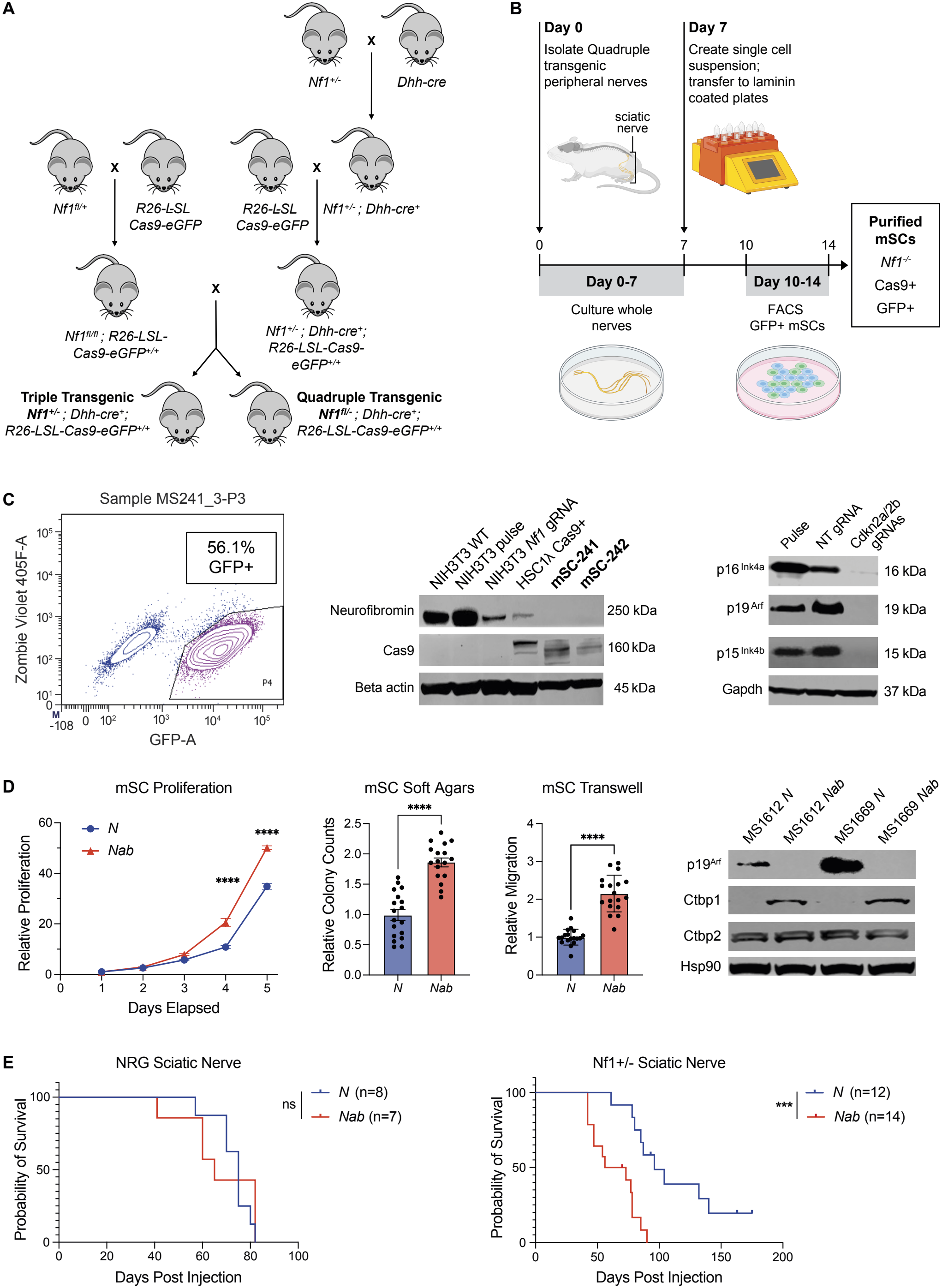
Development of a syngeneic ANNUBP mouse model. **A)** Generation of quadruple transgenic donor mice for harvesting of *Nf1*-deficient primary murine Schwann cells. **B)** Timeline for isolation of primary murine Schwann cells, created with BioRender. **C)** Left, representative FACS plot demonstrating enrichment of GFP+ primary murine Schwann cells from single donor animal mSC-241 following isolation in 1B. Center, representative western blot demonstrating complete loss of neurofibromin and expression of Cas9 in two independent primary murine Schwann cell lines. Right, representative western blot illustrating loss of tumor suppressor proteins following transfection of CRISPR guide RNAs targeting *Cdkn2a/b* in murine donor mSC-241. **D)** *In vitro* hallmarks of oncogenic assessment of *N* and *Nab* mSCs through 5-day Alamar blue proliferation assay (left), 21-day soft agar colony forming assay (center), and 24h Transwell migration assay with representative western blot demonstrating induction of Ctbp1 expression following loss of p19^Arf^ (right). Significance determined by unpaired Student’s *t*-test or Two-way ANOVA (**** *P* < 0.0001). **E)** Kaplan-Meier survival analysis following sciatic nerve pocket injection. Left: Overall survival of immunocompromised NRG mice transplanted with *N* or *Nab* mSCs. Right: Overall survival of syngeneic, immunocompetent *Nf1^+/−^* mice transplanted with *N* or *Nab* mSCs. Statistical significance determined by log-rank (Mantel-Cox) test (*** *P* < 0.001).

### Isolation of murine Schwann cells from genetically engineered mouse peripheral nerves

Mice of the desired quadruple transgenic genotype were euthanized using a CO_2_ chamber, then various peripheral nerves (i.e. sciatic nerve/brachial plexus) were immediately isolated and placed in phosphate buffered saline (PBS) on ice. Sections of peripheral nerve were dipped in 70% ethanol (EtOH) for 20 seconds, followed by a rinse of PBS supplemented with 1x antibiotic-antimycotic (anti-anti) to rinse off EtOH. Nerves were transferred to ultra-low adherent petri dishes and incubated in peripheral nerve media (PM) containing Dulbecco’s Modified Eagle’s Medium (DMEM), 10% fetal bovine serum (FBS), 2μM forskolin, 50ng/mL neuregulin, 1x N2 supplement, and 1x antibiotic-antimycotic for 7 days. Media was changed after four days or when media yellowing was observed. After 7 days, nerves were minced with a sterile scalpel in a new petri dish with a drop of PBS to keep nerves moist. After creating a slurry, nerves were dissociated with media containing DMEM, 10% FBS, 1x anti-anti, collagenase type I, and dispase protease type II for 3 hours at 37°C, mixing every hour. Dissociated cells were spun down at 400 x g for 5 minutes and resuspended in PM media. The bulk peripheral nerve culture was plated onto poly-L-lysine (0.05mg/mL) and laminin (10µg/mL) coated tissue culture plates. Once confluent, bulk peripheral nerve cultures were subjected to fluorescence activated cell sorting (FACS) on a 4-laser BD FACSAria II to isolate GFP+ Schwann cells. These pure Schwann cell cultures were seeded into poly-L-lysine and laminin coated plates as previously described (17) and shown in Figure 1B for downstream analyses.

### Differentiation of iPSCs to Schwann cell precursors and Schwann cells

Normal human iPSCs (JHU149i) reprogrammed from peripheral blood mononuclear cells via non-integrating episomal plasmid were obtained from WiCell (Madison, Wisconsin, USA) and differentiated to Schwann cell precursors and further to Schwann cells following the protocol described in Kim et al. (18). Slight modifications to Schwann cell media (SCM) used to maintain iPSC-SCs contained 1x N2 supplement, 10% FBS, 2μM forskolin, 100ng/mL NRG1, and 1x antibiotic-antimycotic in DMEM media with L-glutamine.

### Generation and analysis of CRISPR/Cas9 knockouts

Targeted knockout of genes in either human or mouse cells was carried out in primary murine Schwann cells using the NEON transfection system (Invitrogen, Carlsbad, California, USA), or in human iPSC-derived Schwann cells using Amaxa 4D-nucleofector system (Lonza, Basel, Switzerland) according to each manufacturer’s protocol. Experimental cell lines were generated by transfecting 10µL NEON tips with 250,000 cells and 100pmoles gRNA (Synthego, Redwood City, California, USA). Control zaps included 1.0µg GFP mRNA to assess transfection efficiency. Nucleofection of 1.0µg Cas9 mRNA (Trilink, San Diego, California, USA, cat. #L-7606)) and 100pmoles gRNA (Synthego) was performed in P3 solution using 16-well Nucleocuvette strips (Lonza #V4XP-3032) with pulse code CB-150. After 48 h, genomic DNA was harvested (Thermo, Carlsbad, California, USA, cat# K0512) and gRNA cut sites were PCR amplified and subjected to Sanger DNA sequencing and downstream Inference of CRISPR Edits (ICE) analysis, as per Synthego corporation, to confirm efficient insertion/deletion (indel) formation and knockout generation. PCR primers for indel analysis are listed in supplementary Table 1.

### Immunoblotting

Western blot analysis was performed on cell lysates prepared using RIPA buffer (Sigma) supplemented with protease and phosphatase 2 and 3 inhibitor cocktails (Sigma-Aldrich, Burlington, Massachusetts, USA). Cell lysates were then separated by a 4-12% SDS-PAGE, transferred to a PVDF membrane (Bio-Rad, Hercules, California, USA), and incubated in either 5% non-fat milk powder or 1% bovine serum albumin in TBS-T for 1 h at room temperature. Membranes were incubated in primary antibody overnight at 4°C at the dilutions listed in Supplementary Table 1. Membranes were washed and incubated in appropriate horseradish peroxidase (HRP)-conjugated secondary antibodies for 1 hour. Proteins were detected on a LI-COR Odyssey Fc instrument using a chemiluminescent (HRP) substrate (Advansta, San Jose, California, USA). The 12-230 kDa size module (ProteinSimple, San Jose, California, USA, cat. #92 SM-W004) or the 66-440 kDa size module (ProteinSimple, cat.#SM-W005) of the Wes Simple Western (ProteinSimple) was also used for immunoblotting analysis. Primary and secondary antibodies and concentrations are listed in supplementary Table 1.

### Immunofluorescence

Cells were grown to ∼70% confluency on either poly-L-lysine coated coverslips or 8-well Nunc LabTek II chamber slides (Thermo-Fisher Scientific, Waltham, Massachusetts, USA) and fixed using either 4% paraformaldehyde in PBS for 10 min at room temperature or using chilled (−20°C) methanol for 5 min. For samples fixed using paraformaldehyde, permeabilization was performed by treatment with 0.1% Triton X-100 in PBS for 10 min. Cells were blocked with the appropriate serum (10% in PBS+0.1% Tween 20) matching the host animal that the secondary antibody was raised in. Primary antibodies were diluted in 1% BSA in PBS-T and incubated with samples overnight at 4°C. Samples were washed three times then stained for 1 h in the dark with diluted secondary antibodies in 1% BSA in PBS. Again, samples were washed three times then coverslips were mounted using ProLong Diamond Antifade Mountant with DAPI (Thermo-Fisher Scientific). Images were captured and analyzed using Cytation 5 cell imaging multimode reader and included Gen5 software v13 (BioTek, Winooski, Vermont, USA).

### RNA extraction and quantitative reverse transcriptase PCR

RNA was first extracted from either fresh or snap frozen cell culture pellets using QIAshredder columns (Qiagen, Venlo, Netherlands) and the RNA Mini Kit (Life Technologies, Waltham, Massachusetts, USA) and reverse transcribed into cDNA using the Transcriptor First Strand cDNA Synthesis Kit (Roche, Basel, Switzerland), following the manufacturer’s instructions. Quantitative RT-PCR was performed using the FastStart SYBR Green Master mix (Roche) on a Bio-Rad CFX96 Touch Real-Time PCR Detection System with primers (18) listed in supplementary Table 1.

### Proliferation, migration, and soft agar transformation assays

#### Alamar Blue proliferation assay

Cells (2.5 × 10^3^ cells/well) were seeded in 96-well plates. Alamar blue (Thermo-Fisher Scientific) was added after 24 h and incubated at 37°C for 3 h. Fluorescence was measured using a Cytation 5 plate reader (BioTek) at 24, 48, 72, and 96 hours post-plating for human iSCs, with an additional 120 hour timepoint recorded for murine Schwann cells.

#### Transwell migratory assay

Cells were plated at 1.0 × 10^4^ cells per well in a 24-well plate insert containing a transparent polyethylene terephthalate (PET) membrane with an 8.0 µm pore size (Corning, Corning, New York, USA). Appropriate media containing FBS was added to the wells first, followed by the cell culture inserts containing cells in FBS-free media and incubated at 37° C for 24 h. After incubation the inserts were depleted of cells so only migrating cells that made it to the underside of the insert were quantified. Migrating cells were stained with crystal violet solution and imaged using the EVOS M5000 imaging system (Thermo-Fisher Scientific). Migrating cells were manually quantified as described in Bhunia et al.(19) using ImageJ software v1.54 (National Institutes of Health, Bethesda, MD, USA) and data were analyzed using Microsoft Excel (Microsoft Corporation, Redmond, Washington, USA) and graphed using GraphPad Prism 9 (GraphPad Software, San Diego, California, USA).

#### Soft agar colony forming assay

Cells (1.0 × 10^4^ cells/well) were seeded into a 0.35% agar solution placed on top of a 0.5% agar in six-well plates and allowed to incubate for 1–4 weeks. The resultant colonies were fixed, divided into four quadrants, and imaged using microscopy. Colonies were quantified via ImageJ v1.54 software using a standard colony quantification macro (20).

### RNA Sequencing and Bioinformatics Analysis

Total RNA was extracted from biological replicates (n = 3 per condition) using standard protocols described above. RNA-seq libraries were constructed using the TruSeq Stranded Total RNA Library Prep kit (Illumina, San Diego, California, USA). High-throughput paired-end sequencing (2 × 150 bp) was performed on an Element Biosciences (San Diego, California, USA) AVITI system at the University of Minnesota Genomics Center (UMGC). Initial quality assessment of raw sequencing reads was conducted using FastQC (v0.11.9 (21)). Low-quality bases and adapter sequences were trimmed using Trimmomatic (v0.39 (22)).

Preprocessed reads were quantified via pseudoalignment using Kallisto (v0.46.2 (23)) mapped against the appropriate reference transcriptomes: human genome build GRCh38/hg38 for human-derived samples and mouse genome build GRCm38/mm10 for murine-derived samples.

#### Differential Expression and Pathway Analysis

Gene-level count estimates were imported into R (v4.3) using tximport (24). Differential gene expression analysis was performed using the DESeq2 package (v1.40) (25). To remove low-abundance transcripts, genes were filtered to retain only those with counts per million (CPM) > 1 in at least three biological samples. Genes meeting an adjusted *P*-value (FDR) < 0.05 and an absolute log_2_ fold-change (| log_2_ FC |) > 1 were defined as significantly differentially expressed. Gene set enrichment analysis (GSEA) was performed using the clusterProfiler R package (v4.8) and the Hallmark gene set collection from the Molecular Signatures Database (MSigDB) (26–28). Raw and processed RNA-seq data generated in this study will be deposited in the NCBI Gene Expression Omnibus (GEO) database (29) following peer-review.

### Subcutaneous implantation of tumor cells

Cells were grown to 70% confluence, harvested and prepared for injection of 1.0 × 10^6^ cells in 200 μL of a 1:1 (v/v) mixture of media and Matrigel (30). Mice were anesthetized with 2-3% isoflurane in oxygen and hair was removed from flanks and cleaned with 70% ethanol prior to subcutaneous injection. Cell/Matrigel suspension was loaded into 1 mL Luer-lock sterile syringes fitted with 27 gauge (G) needles for injection.

### Sciatic Nerve Pocket Injection

Mice were injected with Buprenorphine ER (Zoopharm, Swedesboro, New Jersey, USA) at 0.5-1 mg/kg, SC, 2-4 hours prior to surgery. Mice were then anesthetized using a ketamine/xylazine injection until they no longer withdrew their hindlimb to a toe pinch stimulus. Animals were placed on the stomach, with their hind legs spread. The mouse was covered with a sterile drape, with the surgical window exposed. Hair on the flank was removed and the flank was sterilized. Then, immediately prior to surgery, local analgesia (bupivacaine/lidocaine) was administered locally as an infiltrate at the site of the surgical incision. An incision was made through the skin of the flank just below and parallel to the femur. A pair of sharp-tipped scissors was used to blunt dissect through connective fascia to expose the sciatic nerve. With a pair of sharp-tipped curved forceps, we carefully dissected under the nerve, loosening it from the underlying muscle. Cells were grown to 70% confluence, harvested and prepared for injection of 1.0 × 10^6^ cells in 50 μL of a 1:1 (v/v) mixture of media and Matrigel. The cell/Matrigel suspension was loaded into 0.3 mL syringes and fitted with a 25 G needle. Following injection, the nerve was carefully placed back into its original location under the muscle. The surgical incision was closed with Vetbond surgical glue (3M, St. Paul, Minnesota, USA). Injected animals were assessed regularly for complications and signs of tumor growth after surgery.

### *In vitro* drug studies

iPSC derived Schwann lineage cells or modified murine Schwann cells were seeded into 384-well plates (1.0 × 10^3^ cells/well) using a Biomek 2000 (Beckman Coulter, Brea, California, USA), or 96-well plates (2.5 × 10^3^ cells/well) using a multichannel pipettor 24 hours prior to experiments. All drug treatments were added in triplicate wells per dose in a 12-point two-fold dose-response manner using the acoustic Echo 550 liquid dispenser (Labcyte, San Jose, California, USA) or manually. At 48 hours post-drug treatment, cells were incubated with alamarBlue reagent (Thermo-Fisher Scientific, cat. #DAL1100) and fluorescence was read on a CLARIOstar microplate reader (BMG LABTECH, Ortenberg, Germany) or Cytation 5 microplate reader (BioTek). Cell viability was calculated by fluorescence of experimental wells in percent of unexposed control wells with blank values subtracted. Single drug dose-response curves were generated using GraphPad Prism’s nonlinear regression log(inhibitor) vs. response-variable slope model. Drug combination matrices and synergy experiments were calculated and visualized using BLISS synergy scores and output from SynergyFinder 3.0 (31).

### H&E and Immunohistochemistry (IHC)

Histology was performed by HistoWiz Inc. (Long Island City, New York, USA) using their standardized and fully automated workflow. Tumor samples were collected, fixed in 10% formalin for 24 h, then transferred to 70% EtOH for at least 24 h and shipped to HistoWiz where they were processed, embedded in paraffin, and sectioned at 4 μm. Immunohistochemistry was performed on a Bond Rx Autostainer (Leica Biosystems, Nussloch, Germany) with enzyme treatment (1:1000) using standard protocols. Bond Polymer Refine Detection (Leica Biosystems) was used according to the manufacturer’s protocol. After staining, sections were dehydrated and film coverslipped using a TissueTek-Prisma and Coverslipper (Sakura Finetek, Torrance, California, USA). Whole slide scanning (40x) was performed on an Aperio AT2 (Leica Biosystems). Quantification of IHC was conducted using ImageJ and pre-installed image processing plugins (v1.54r (32)). For immune cell populations (CD4+, CD8+, PD-1+, NK1.1+, CD206+, and MHC-II+), positive infiltration was quantified as the number of positively stained cells per square millimeter (cells/mm^2^) across at least 3–5 representative non-overlapping high-power fields per tumor section (n = 3-5 tumors per genotype). Endothelial vascular density (CD31+) was quantified as the percentage of positive stain area relative to total tumor tissue area. Color deconvolution and intensity thresholding parameters were established on negative control sections and held constant across all samples during batch processing. Antibodies used are listed in supplementary Table 1.

### Untargeted metabolomics

#### Sample preparation

Prior to metabolite isolation, samples were pelleted and stored at −80°C. Metabolic quenching, lysis, metabolite and lipid extraction was performed by adding 1.0mL ice cold 80% aqueous methanol containing 10µM each deuterated (D_3_)-creatinine, (D_3_)-alanine, (D_4_)-taurine, (D_3_)-lactate (Sigma-Aldrich) and 10µL LipidSplash deuterated lipid internal standards (Avanti Polar Lipids. Alabaster, AL) to each sample. Samples were homogenized utilizing MP Bio Matrix A (garnet/ceramic sphere) and subjected to a Folch extraction. Samples were rested on ice for 10 minutes before phase separation via centrifugation at 2500 x g for 15 minutes. 1mL of the aqueous phase was removed and dried to completion under nitrogen gas before being resuspended in 100µL water. 1.5mL of the organic phase was dried to completion under nitrogen gas and resuspended in 100µL 1:1 acetonitrile:isopropanol. 3µL of sample was subjected to online liquid chromatography-mass spectrometry (LC-MS) analysis.

#### Polar Metabolite LC-HRMS Method

Analyses were performed by untargeted liquid chromatography-high resolution mass spectrometry (LC-HRMS). Samples were injected via a Thermo Vanquish UHPLC and separated over a reversed phase Thermo HyperCarb porous graphite column (2.1×100mm, 3μm particle size) maintained at 55°C. For the 20-minute LC gradient, the mobile phase consisted of the following: solvent A (water / 0.1% FA) and solvent B (ACN / 0.1% FA). The gradient flowing at 300µL/min was the following: 0-1min 1% B, increase to 15% B over 5 minutes, continue increasing to 98% B over 5 minutes, hold at 98% B for five minutes, re-equilibrate at 1% B for five minutes. The Thermo IDX tribrid mass spectrometer was operated in both positive and negative ion mode, scanning in ddMS^2^ mode (2 μscans) from 70 to 800 m/z at 120,000 resolution with an AGC target of 2e5 for full scan, 2e4 for ms^2^ scans using HCD fragmentation at stepped 15,35,50 collision energies. Source ionization setting was 3.0 and 2.4kV spray voltage respectively for positive and negative mode. Source gas parameters were 35 sheath gas, 12 auxiliary gas at 320°C, and 8 sweep gas. Calibration was performed prior to analysis using the Pierce^TM^ FlexMix Ion Calibration Solutions (Thermo Fisher Scientific). Integrated peak areas were then extracted manually using Quan Browser (Thermo Fisher Xcalibur ver. 2.7). Untargeted differential comparisons were performed using Compound Discoverer 3.3 (Thermo-Fisher Scientific) to generate a ranked list of significant compounds with tentative identifications from BioCyc, KEGG, and internal compound databases. Purified standards were then purchased and compared in retention time, m/z, along with ms2 fragmentation patterns to validate the identity of significant hits.

### RNAseq and Metabolomics Integration

Integration of bulk transcriptomics and untargeted metabolic profiles was completed using Metaboanalyst 6.0 (33) via the Joint Pathway Analysis module. Significant transcriptomic candidates were defined as those with a *p* < 0.05 and Log_2_(Fold change) greater than 1 or less than −1. The complete untargeted peak list for metabolomics was utilized with no filtering. Pathway analysis for integrated metabolic pathways and all pathways integrated were visualized using hypergeometric test for enrichment analysis, degree centrality for topology measure, and combined queries for integration methods.

### Nucleoside rescue in depleted folic-acid & methotrexate conditioned media

Primary murine Schwann cells (mSCs) and human iPSC-derived Schwann cells (iSCs) were cultured using the described media but under folic acid-depleted conditions, replacing DMEM (Gibco Thermo-Fisher Scientific, cat. #11965118) with folic acid-depleted RPMI base media (Gibco Thermo-Fisher Scientific cat. #27016021). Folic acid-free custom basal medium was supplemented with 10% dialyzed fetal bovine serum (dFBS) (Gibco Thermo-Fisher Scientific, cat. #26400044) to eliminate trace endogenous folates and exogenous nucleosides. Cells were exposed to 1μM methotrexate (MTX) or vehicle (DMSO) in folic acid-depleted media. For nucleoside rescue experiments, treatment media was co-supplemented with either 1μM folinic acid (positive control) or 10μM of individual nucleosides—adenosine, guanosine, cytidine, or thymidine (Sigma-Aldrich). Cells were counted to determine initial (t = 0) and final (t = 96h) cell numbers using the Cellaca MX high-throughput cell counter (Revvity, Waltham, Massachusetts, USA). 96-hour relative cell doubling kinetics were calculated by calculating the fold-change in cell doublings relative to DMSO controls using the following equation:

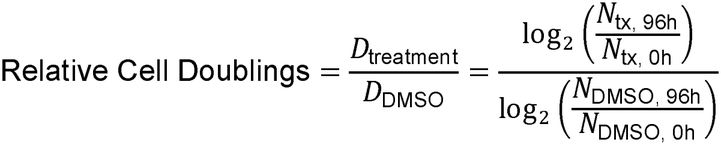

### *In vivo* drug studies

Primary *Nf1*−/− murine Schwann cells and *Cdkn2a/b*−/− edited derivatives (1.0 × 10^6^) in 50% Matrigel (BD Biosciences, Milpitas, California, USA) were injected subcutaneously into the flanks of 6–8-week-old NOD-Rag1null IL2rgnull (NRG) mice (NOD.Cg-Rag1tm1Mom Il2rgtm1Wjl/SzJ; The Jackson Laboratory, Bar Harbor, ME, USA; stock #007799). When tumors reached 250 mm^3^ mice were randomly assigned to treatment groups and administration of drugs was started. All treatments were administered via intraperitoneal (IP) injection at the following doses: mirdametinib 20mg/kg (SelleckChem cat. S1036, Houston, Texas, USA), navtemadlin 20mg/kg (MedChemExpress cat. HY-12296, Monmouth Junction, New Jersey, USA), methotrexate 10mg/kg (SelleckChem cat. S1210). All vehicle treatments contained 5% DMSO, 5% Tween-80, 50% polyethylene glycol (PEG)-300, and 40% H_2_O. Treatments were given three times per week on a M/W/F schedule from the time of animal enrollment to endpoint of tumor volume reaching 2000 mm^3^.

### Statitistical analysis

Data analysis for *in vitro* experiments not described above were performed using GraphPad Prism 11. Statistical significance was determined by unpaired two-tailed Student *t* test between two groups, or by one-way or two-way ANOVA with more than two groups. Each experiment was performed with three biological replicates, each with at least three technical replicates. *P* values of less than 0.05 were considered statistically significant for all analyses.

### Data availability

The RNA-seq data generated in this study are being deposited in the NCBI Gene Expression Omnibus (GEO) and will be made publicly available upon publication. The accession number will be provided prior to acceptance. All other data supporting the findings of this study are available within the article and its supplementary information files, or from the corresponding author upon reasonable request.

## RESULTS

### Generation of an immunocompetent syngeneic ANNUBP mouse model

To evaluate the pathogenesis and therapeutic vulnerabilities of ANNUBP-like tumors within a haploinsufficient *Nf1^+/−^* microenvironment, we created a quadruple transgenic syngeneic, murine model with Schwann cell lineage-specific inactivation of *Nf1* and expression of Cas9. We crossed mice harboring null and “floxed” *Nf1* alleles driven by *Dhh-cre* with conditional *Rosa26-LSL-Cas9-eGFP* reporter mice (Figure 1A). These crosses resulted in pups containing either *Nf1^+/−^* (triple) or *Nf1^−/−^* (quad) Schwann cells expressing Cas9 and reporter eGFP in an *Nf1^+/−^* microenvironment (Figure 1A). At least six months post-weaning, primary peripheral nerve tissue was harvested and processed from quadruple transgenic animals (Figure 1B). Fluorescence-activated cell sorting (FACS) for GFP+ Schwann cells yielded upwards of 50% from the bulk peripheral nerve cell population (Figure 1C, left). Each sacrificed animal was treated as an individual donor resulting in several primary Schwann cell lines. Isolated cell lines mSC-241 and mSC-242 demonstrated complete neurofibromin loss along with robust Cas9 protein expression (Figure 1C, middle).

Homozygous deletion at the *CDKN2A/B* locus represents a defining diagnostic marker distinguishing human ANNUBPs from plexiform neurofibromas (11–13). To model this genetic event, purified *Nf1^−/−^* mSCs from multiple murine donors (MS1612, MS1669, MS1670) were simultaneously transfected with guide RNAs (gRNAs) targeting *Cdkn2a* and *Cdkn2b* leading to complete loss of encoded tumor suppressor proteins p16^Ink4a^/p19^Arf^ and p15^Ink4b^ (Figure 1C, right). The resulting *Nf1^−/−^; Cdkn2a/b^−/−^* (*Nab*) mSCs exhibited increased oncogenic phenotypes *in vitro* compared to *Nf1^−/−^* (*N*) mSC (Figure 1D). *Nab* mSCs exhibited increased proliferative capacity, *in vitro* migration, and soft agar colony formation compared to *N* mSCs (Figure 1D). We found that *N* and *Nab* mSC can become spontaneously immortalized and be maintained beyond 30 passages without further genetic editing (data not shown). All data presented were generated using early passage mSCs (<10 passages). Arf controls proteasomal degradation by inhibiting ubiquitin ligases that target substrates such as p53 and C-terminal binding proteins 1 and 2 (Ctbp1/2). In the absence of Arf control, accumulation of Ctbp1/2 promotes an epithelial-to-mesenchymal transition (EMT) phenotype (34). We probed Ctbp1/2 protein levels in our *N* and *Nab* mSCs and found that intact Arf suppressed Ctbp1 expression in *N* mSCs while loss of Arf led to increased levels of Ctbp1 in *Nab* mSCs (Figure 1D, right). This dysregulation of Ctbp1 may contribute to the increased migratory potential of *Nab* mSCs *in vitro* and reveal a druggable target *in vivo*.

To evaluate the *in vivo* tumorigenic capacity of *N* and *Nab* mSCs and assess the contribution of an immune competent *Nf1^+/−^* microenvironment, mSCs were orthotopically injected into the sciatic nerve pocket (35) of immune deficient *NOD-Rag1^−/−^IL2rg^−/−^* (NRG) recipients or syngeneic, immunocompetent *Nf1^+/−^;Dhh-Cre;R26-LSL-Cas9-eGFP* host mice. In severely immunodeficient NRG recipient mice both *N* and *Nab* mSCs displayed comparable tumor kinetics, resulting in similar survival profiles with median survival reached between 60-75 days post-injection and all animals reaching endpoint by day 82 (Figure 1E, left). In contrast, within the immunocompetent *Nf1^+/−^* microenvironment, *Nf1^−/−^* single mutant tumors were largely controlled or cleared, while co-deletion of *Cdkn2a/b* significantly accelerated disease progression and reduced overall survival (Figure 1E, right). These recipient mice harbored *Dhh-cre* and *R26-LSL-Cas9-eGFP* alleles as they were the littermate triple transgenic mice (Figure 1A) and should be immune-tolerant to any antigens generated by these transgenes (36,37). These data demonstrate that the presence of an immune-proficient, *Nf1*-haploinsufficient microenvironment can delay tumor outgrowth or completely eradicate *Nf1^−/−^* tumors, however, the additional loss of *Cdkn2a/b* confers a decisive *in vivo* growth and immune-evasive advantage.

### *Cdkn2a/b* loss alters the gene expression landscape and promotes an immunosuppressive tumor microenvironment *in vivo*

To determine the role that co-deletion of *Cdkn2a/b* may have in promoting immune evasion *in vivo* we performed bulk RNA-sequencing on primary mSCs *N* and *Nab* cell lines, and *N* and *Nab* sciatic nerve tumors harvested from *Nf1^+/−^* immunocompetent recipients. Gene set enrichment analysis (GSEA) of primary mSC lines revealed that *Cdkn2a/b* deletion led to significant suppression of canonical cell cycle and proliferative programs including E2F targes, G2M checkpoint, and MYC targets relative to *N* mSCs (Figure 2A). Instead, primary *Nab* mSCs displayed enrichment for epithelial-mesenchymal transition (EMT), hypoxia, and KRAS signaling (Figure 2A). Rather than reflecting proliferative arrest (Figure 1D), this transcriptional shift underscores the high baseline cell-cycle activity required to sustain spontaneously immortalized *N* mSCs, whereas *Cdkn2a/b* deletion promotes early invasive plasticity and hypoxia-driven anoikis resistance, consistent with their heightened migratory and anchorage-independent growth capacities (Figure 1D). Within the sciatic nerve microenvironment, *Nab* tumors reversed this *in vitro* suppression and robustly activated classical oncogenic cell cycle machinery through enrichment for E2F targets, MYC targets, and mitotic spindle pathways (Figure 2B). Concurrently, transcriptomic analysis revealed selective suppression of pro-inflammatory cascades in *Nab* tumors, characterized by marked downregulation of TNF-α via NF-κB, inflammatory response, and allograft rejection pathways (Figure 2B). Top differentially expressed individual transcripts in *Nab* tumors further demonstrated upregulation of stemness and neural crest progenitor-associated factors (*Pax3, Hoxa9*) alongside immunosuppressive transcripts *Mettl3* and *Fgl1*, respectively (Supplementary Figure 1).

**Figure 2:**
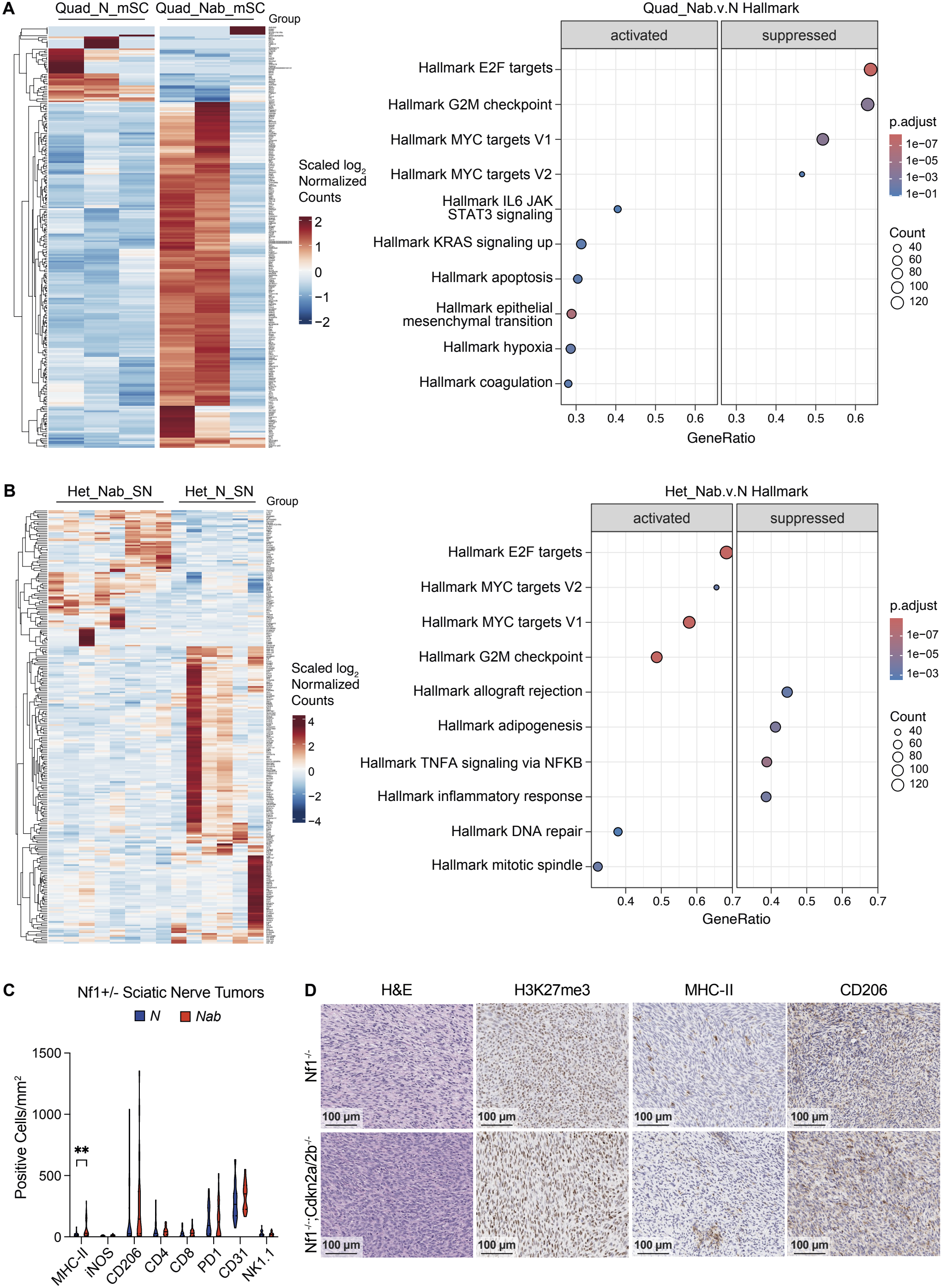
Gene expression and histological analysis of murine ANNUBP cell lines and tumors. **A)** Primary mSC *in vitro* transcriptomics. Heatmap of top 250 differentially expressed genes (left) and Hallmark pathway enrichment (right) comparing *Nab* to *N* primary mSCs. **B)** Sciatic nerve tumor transcriptomics. Heatmap of top 250 differentially expressed genes (left) and Hallmark pathways (right) from allografted *N* and *Nab* sciatic nerve tumors in *Nf1^+/−^* recipient mice. **C)** Immune microenvironment quantification. IHC quantification of marker density (cells/mm^2^) for immune and vascular markers across *N* and *Nab* sciatic nerve tumors (** P < 0.01). **D)** Representative H&E staining and IHC for H3K27me3, MHC-II, and CD206 in *N* and *Nab* tumor sections.

To further investigate the role of *Cdkn2a/b* loss and decreased tumor latency in *Nf1^+/−^* immunocompetent hosts, we performed hematoxylin and eosin (H&E), and immunohistochemistry (IHC) staining on endpoint sciatic nerve tumors (Figure 2D). H&E staining revealed *N* tumors displayed relatively lower cellularity with abundant stroma while *Nab* tumors exhibited marked hypercellularity and architectural disorganization (Figure 2D). Quantitative IHC profiling confirmed that tumors from both genotypes were well vascularized with a dense CD31+ endothelial network, and some infiltrating T cell and NK cell populations (CD4+, CD8+, PD-1+, and NK1.1+) (Figure 2C). Although *Nab* tumors were highly cellular, they retained histone 3 lysine 27 tri-methylation (H3K27me3) positivity, a marker of functional polycomb repressive complex 2 (PRC2) which is frequently lost in MPNST (10), and lacked necrotic features. The most abundant stain in our samples was CD206 a marker associated with M2-like or immunosuppressive tumor-associated macrophages (38–40). Among all surveyed immune markers, MHC-II was uniquely and significantly upregulated in *Nab* tumors compared to *N* controls (*p* < 0.01). This finding in *Nab* tumors, along with the presence of extensive CD206+ cells and elevated expression of inhibitory Lag3 ligand *Fgl1* leads us to believe that loss of *Cdkn2a/b* in ANNUBP tumors may trigger remodeling of *Nf1^+/−^* myeloid cells that could impair infiltrating T-cell function, thereby accelerating tumor development and reducing survival in our orthotopic model.

### Targeted Drug Screening Identifies MDM2i and Antifolate sensitivity in *Cdkn2a/b*-Deficient ANNUBP mSCs

To identify genotype-specific therapeutic vulnerabilities associated with *Cdkn2a/b* loss, we performed a targeted small-molecule drug screen using several independent primary mSC donor lines. Twelve-point dose-response curves were generated for both *Nf1^−/−^*(*N*) and *Nf1^−/−^*+ *Cdkn2a/b^−/−^*(*Nab*) derivative cell lines *in vitro*. We were unable to culture either *Nf1^+/+^* or *Nf1^+/−^* primary murine Schwann cells long term, following isolation as described in Figure 1B, and did not test drugs against mSCs of these genotypes. Other investigators have subjected ANF/ANNUBP models to small molecule inhibitors of cyclin-dependent kinases (CDKis) (14,41) which were included in our screen (Supplementary Figure 2), in addition to several candidate drugs recently described by our group (30) to selectively kill *NF1^−/−^* immortalized human Schwann cells (Supplementary Figure 2). We observed inter-donor variability to responses to several candidate CDKis (Supplementary Figure 2) and the MEK-inhibitor mirdametinib yielded only modest selective killing of *Nab* mSCs compared to *N* mSC, and only in a single donor (Figure 3A, top). Several inhibitors of Mouse Double Minute 2 (MDM2) are currently in clinical development (42,43) to restore p53 activity in cells that lack p14^ARF^/p19^arf^ controlled negative regulation of MDM2. When treated with the MDM2i navtemadlin, all three of our *Nab* donor cell lines were selectively killed compared to their control *N* cells (Figure 3A, middle). Intriguingly, we found the antifolate methotrexate (MTX) particularly toxic to our *Nab* mSC cell lines as in all three donors ∼50% killing was achieved at a dose of 1μM within an appreciable therapeutic window (Figure 3A, bottom).

**Figure 3:**
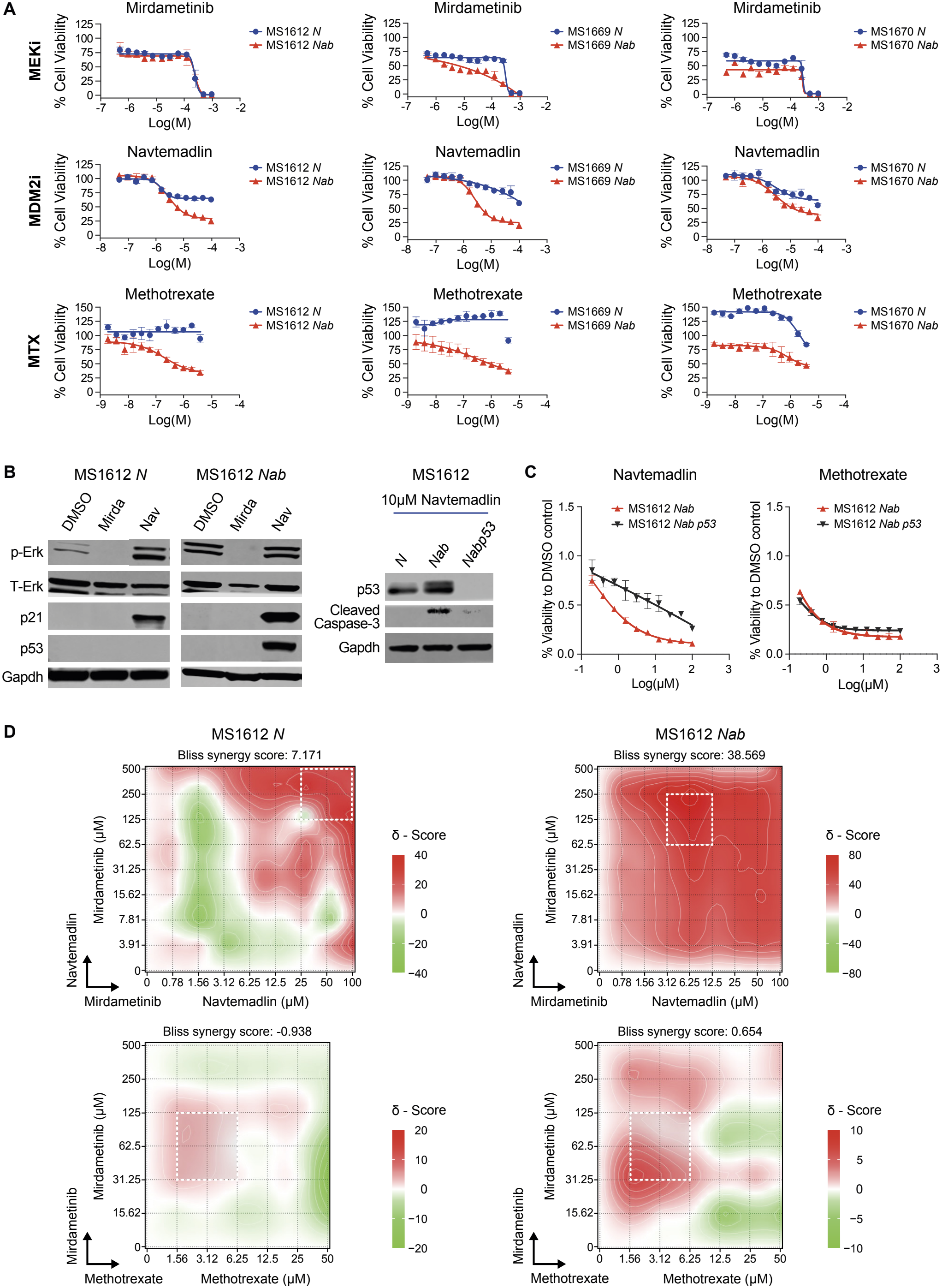
Identification of murine ANNUBP specific drug sensitivities and synergy. **A)** Twelve-point dose-response curves of MEK-inhibitor mirdametinib (top), MDM2-Inhibitor navtemadlin (middle), and antifolate methotrexate (bottom) against several independent primary mSC *N* and *Nab* cell lines. Assays were run in triplicate with the mean ± SD plotted. **B)** Left, representative traditional Western blot of mSCs following 24h *in vitro* treatment with indicated compounds. Right, representative traditional Western blot of *Nab* mSC with additional p53 knockout following 48h navtemadlin treatment *in vitro*. **C)** Ten-point dose-response curves of MDM2-inhibitor navtemadlin (left), and antifolate methotrexate (right) against primary *Nab* mSC and *Nab* + *Trp53^−/−^* (*Nabp53)* derivative lines. Assays were run in triplicate with the mean ± SD plotted. **D)** Synergistic drug interaction surface maps. Representative Bliss synergy landscapes for combinations of mirdametinib with navtemadlin (top) or methotrexate (bottom) evaluated in *N* and *Nab* MS1612 murine Schwann cells. Color gradients depict Bliss delta (δ) scores indicating synergy (red) or antagonism (green). Overall Bliss synergy scores are indicated above each matrix plot (n = 3 independent experiments).

To investigate the molecular mechanism of navtemadlin sensitivity, we evaluated p53 pathway activation following drug exposure. Loss of *Cdkn2a* (p19^Arf^) disrupts endogenous p19-mediated sequestration of MDM2, thereby enhancing rates of p53 degradation, a process reversed by navtemadlin treatment which stabilizes p53 (44–46). Immunoblot analysis following 24 h navtemadlin treatment demonstrated induction of downstream p53 target p21 in both *N* and *Nab* cells; however, robust stabilization of p53 protein was restricted exclusively to *Nab* cells (Figure 3B, left). To confirm that stabilization of p53 is required for navtemadlin-mediated cell death, we generated a CRISPR knockout of *Trp53* in *Nab* cells. Loss of p53 ablated navtemadlin-induced cleaved caspase-3 expression (Figure 3B, right) and near complete rescue from navtemadlin toxicity (Figure 3C, left). These p53-deficient *Nab* cells retained sensitivity to methotrexate treatment (Figure 3C, right) demonstrating that MTX kills *Nab* cells through a p53-independent mechanism.

As single-agent mirdametinib has yielded meaningful clinical results in NF1 plexiform neurofibroma patients (47) but did not selectively kill our ANNUBP murine cells, we first confirmed suppression of phosphorylated Erk following mirdametinib treatment *in vitro* (Figure 3B). We further tested whether combining MEKi with candidate targeted agents could yield synergistic effects. Matrix drug combination profiling revealed genotype-restricted synergistic interaction. In *N* mSCs, combining mirdametinib with navtemadlin produced minimal synergy (matrix average Bliss score = 7.171) (Figure 3D, top left). However, loss of *Cdkn2a/b* dramatically expanded the synergistic landscape across the matrix, raising the overall Bliss score to 38.569 in *Nab* cells (Figure 3D, top right). Combining mirdametinib with methotrexate revealed localized synergy at intermediate doses of mirdametinib and lower concentrations of MTX (Figure 3D, lower left). Loss of *Cdkn2a/b* moderately expanded this synergistic window, particularly at higher mirdametinib concentrations. These data suggest that *Cdkn2a/b* deficiency sensitized our ANNUBP-like *Nab* cells to p53-dependent apoptosis via MDM2 blockade which can synergize with MEKi. While observed single-agent MTX sensitivities are robust, combination with MEKi may accentuate these effects.

### Generation of human iPSC-ANNUBP model for complementary drug studies

To establish human translational relevance and determine whether the phenotypes observed in our murine model reflect conserved human biology in a less transformed context, we generated gene-edited ANNUBP model human iPSC-derived Schwann cells (iSCs). Utilizing a healthy donor-derived iPSC line generated via non-integrating reprogramming, we first attempted to generate combinations of *NF1^−/−^; CDKN2A/B^−/−^*(*N; NAB*) knockout clones and differentiate to Schwann cell precursors (iSCPs) and further to Schwann cells (iSCs) using published methods (18). Targeted quantitative reverse transcriptase PCR (qRT-PCR) following differentiation of these clones revealed heightened iSCP-related transcripts and lower expression of iSC transcripts relative to wild-type in both *N* and *NAB* clonal iSC derivatives (Supplementary Figure 3). To ensure we initiated our gene editing in bona fide iPSC-derived Schwann cells we targeted fully differentiated wild-type iSCs for CRISPR/Cas9 mediated genetic knockout (Figure 4A). Nucleofection of iSCs with Cas9 mRNA and *NF1* gRNA yielded highly efficient neurofibromin protein knockout (Figure 4B, left). Subsequent simultaneous nucleofection with gRNAs against *CDKN2A/B* resulted in near complete loss of encoded tumor suppressor proteins p16^INK4A^, p14^ARF^, and p15^INK4B^ (Figure 4B, right). RT-qPCR profiling of SCP-related transcripts (18) revealed broad downregulation across both fully differentiated wild-type and gene edited iSCs (Figure 4C, left). Specifically, single loss of *NF1* and combined loss of *NF1* + *CDKN2A/B* induced significant downregulation of *GAP43, SOX10,* and *MPZ* relative to wild-type iSC (Figure 4C, left). Probing of iSC transcripts revealed a more than 5-fold increase in *PLP1* and *S100*β expression and >50-fold increase in *PMP22* in wild-type iSCs following differentiation from iSCPs (Figure 4C, right). Deletion of *NF1* and *CDKN2A/B* in iSCs led to increased levels of *PMP22* expression but maintained similar levels of *PLP1* and *S100*β relative to the iSCP state, indicating a unique Schwann cell state in *N* and *NAB* iSCs compared to wild type iSCs. Given the lack of increase of canonical Schwann cell transcript *S100*β levels in *NAB* iSCs compared to *WT*, we performed immunofluorescent staining of S100β and confirmed its expression is detectable at the protein level in our ANNUBP model *NAB* iSCs (Figure 4D). These data suggest that homozygous loss of *NF1* or *NF1* and *CDKN2A/B* impairs efficient differentiation to iSC.

**Figure 4:**
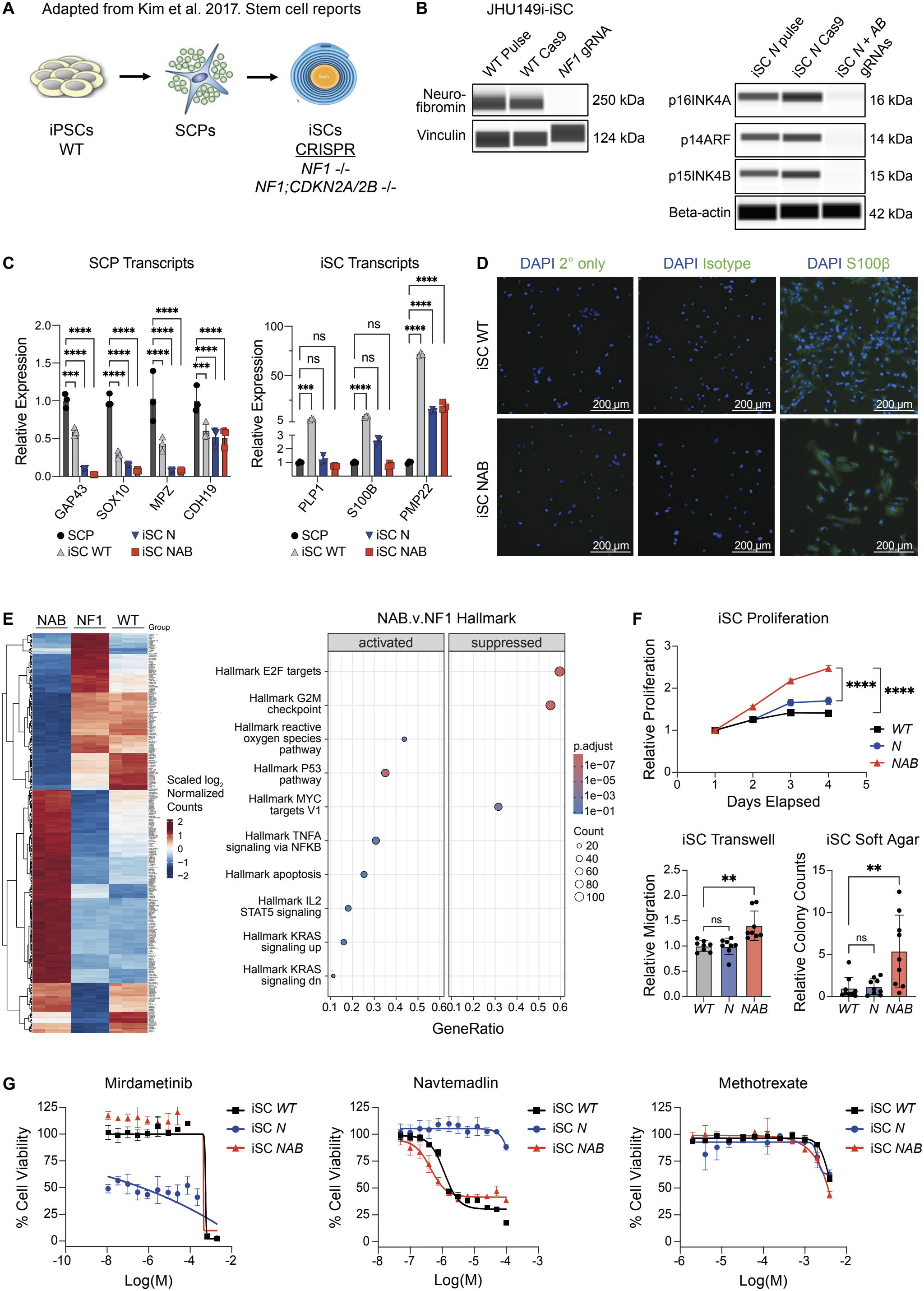
CRISPR engineering of *N* and *NAB* deficient human iPSC-derived Schwann cells recapitulates ANNUBP-like phenotypes and therapeutic vulnerabilities. **A)** Overview of differentiation of Schwann cells from wild-type human iPSCs and subsequent CRISPR editing of *NF1* and *CDKN2A/B* at the Schwann cell stage. Created with BioRender. **B)** Representative digital WES lane views of neurofibromin protein levels in guide RNA nucleofected iPSC-Schwann cells (iSC) (left) and tumor suppressor proteins following nucleofection of *NF1*-deficient iPSC-Schwann cells (iSC *N*) with *CDKN2A/B* guide RNAs (right). **C)** RT-qPCR relative expression of Schwann cell precursor and mature Schwann cell transcripts across SCP, wild-type (iSC *WT*), *NF1*-deficient (iSC *N*), and *NF1/CDKN2A/B*-deficient (iSC *NAB*) lines (n = 3 biological replicates; *** *P* < 0.001; **** *P* < 0.0001; ns, not significant). **D)** Representative immunofluorescence images of JHU iSC *WT* and JHU iSC *NAB* cells stained for S100β and counterstained with DAPI. Controls include secondary-antibody-only (2° only) and isotype-matched IgG. **E)** Hierarchically clustered heatmap of top 250 differentially expressed genes (left) and Hallmark GSEA dot plot (right) highlighting activated and suppressed signaling pathways in human iSC *NAB* relative to *N* iSC and *WT* controls. F) *In vitro* oncogenic assessment of *WT*, *N,* and *NAB* human iSCs through 4-day Alamar blue proliferation assay (Top), 24h Transwell migration assay (Lower left), and 21-day soft agar colony forming assay (Lower right). Significance determined by unpaired Student’s *t*-test or Two-way ANOVA (** *P* < 0.01, **** *P* < 0.0001). **G)** Twelve-point dose-response curves of MEK-inhibitor mirdametinib (left), MDM2-inhibitor navtemadlin (middle), and antifolate methotrexate (right) against human iPSC-Schwann cells. Assays were run in triplicate with the mean ± SD plotted.

Bulk RNA-sequencing of *WT*, *N*, and *NAB* human iSCs revealed distinct transcriptional clustering between iSC genotypes (Figure 4E, left). Gene Set Enrichment Analysis (GSEA) comparing *NAB* iSCs to *N* single-mutant controls demonstrated pathway reprogramming driven by *CDKN2A/B* co-deletion (Figure 4E, right). Consistent with primary murine Schwann cells *in vitro*, human *NAB* iSCs exhibited significant suppression of canonical cell cycle and proliferative hallmark gene sets, including E2F Targets, G2M Checkpoint, and MYC Targets V1 (Figure 4E, right). *CDKN2A/B* loss induced significant enrichment of p53, Apoptosis, and Reactive Oxygen Species (ROS) pathways (Figure 4E, right). At the individual transcript level, *NAB* iSCs significantly upregulated key feedback regulators of hyperactive RAS/MAPK signaling (*DUSP4*, *DUSP6*, *FGF5*), pro-survival and anti-apoptotic mediator (*BCL2L1*), cell cycle progression factors (*CCND2*, *CREB5*), extracellular matrix remodeling genes (*MMP15*), and oncogenic signaling receptors (*WNT7B*, *IL13RA2*) compared to *N* iSC (Supplementary Figure 4). Additionally, *NAB* cells exhibited marked downregulation of mature Schwann cell structural transcripts, such as periostin (*POSTN*), compared to WT or *N* iSC, reflecting a partially dedifferentiated, pro-migratory state (Supplementary Figure 4).

To investigate the effects of *NF1* and *CDKN2A/B* loss on hallmarks of oncogenic transformation of iSCs, cells were assayed for proliferation, migration, and colony-forming *in vitro*. *NAB* iSCs displayed significantly increased 2D growth after 4 days relative to both wild-type and *N* iSCs (Figure 4F, top). NF1-associated MPNST are lesions capable of local and distant invasion, and tumor derived cell lines can grow in an anchorage independent fashion (10,48). We subjected our iSCs to Transwell migration assays and observed a slight increase in migratory ability of *NAB* iSCs compared to *N* iSCs (Figure 4F, lower left). In soft agar colony assays *NAB* iSCs generated the largest number of individual colonies compared to wild-type and *N* iSCs (Figure 4F, lower right). To compare the effects of ANNUBP specific candidate drugs identified in primary mSCs (Figure 3A), human iSCs were treated with the MEKi mirdametinib and we observed induced selective cytotoxicity in *N* iSCs relative to wild-type, however, loss of *CDKN2A/B* reversed this sensitivity and the *NAB* iSC dose response curve nearly overlayed that of the wild-type (Figure 4G, left). Dosing of MDM2i navtemadlin revealed resistance in *N* iSCs, and a modest selectivity for *NAB* over *WT* iSC at lower doses (Figure 4G, center). Treatment with the highest achievable doses of methotrexate failed to kill any iSC genotype and selective toxicity between genotypes was absent (Figure 4G, right), contrary to our mSC results where methotrexate was highly toxic to *Nab* mSCs (Figure 3A, bottom). As methotrexate is an S-phase dependent antimetabolite, this could be due to the decreased proliferation of *NAB* iSCs after 72h (2.18 average fold increase, Figure 4F) relative to 72h *Nab* mSC proliferation (7.87 average fold increase, Figure 1D). Additional CDKis and other candidate drug responses were tested against iSCs with only the CDKi Ribociclib demonstrating some appreciable selectivity for *NAB* vs *N* iSCs (Supplementary Figure 5).

### Metabolomic analyses reveal methotrexate sensitivities in ANNUBP cell models

Given the differences in methotrexate toxicity we found between murine and human *NF1^−/−^*+ *CDKN2A/B^−/−^* Schwann cells, and methotrexate’s role as an antifolate disrupting the function of dihydrofolate reductase (DHFR) we turned to metabolomic analysis to uncover potential species-specific metabolic processes following loss of *CDKN2A/B*. As methylthioadenosine phosphorylase (MTAP) functions in purine nucleotide salvage and its loss could heighten methotrexate sensitivity (49) we confirmed MTAP expression in both our murine and human Schwann cells of all genotypes (Supplementary Figure 6). To map metabolic consequences, we extracted metabolites from basal state murine mSCs and human iSCs and performed integrated transcriptomic and metabolic pathway analysis using MetaboAnalyst (33) (Figure 5A). In murine *Nab* mSCs, integrated enrichment centered on one-carbon pool by folate, cysteine and methionine metabolism, and drug metabolism, possibly explaining why methotrexate treatment could disrupt one-carbon metabolism in these cells (Figure 5B, left). Human *NAB* iSCs integration converged on pyrimidine metabolism, aligning with increased demand for nucleotide synthesis necessary for proliferation (Figure 5B, right). Specifically examining human iSC metabolomes, we saw distinct clustering by genotype (Figure 5C, left) and unique differentially abundant metabolites across genotypes (Figure 5C, right). We performed metabolite pathway analysis on all pairwise genotype comparisons (Supplementary Figure 6) to determine unique pathways utilized by *NAB* iSCs and confirmed that enrichment of pyrimidine metabolism is specifically due to loss of *CDKN2A/B* in our human iSC model (Figure 5D).

**Figure 5:**
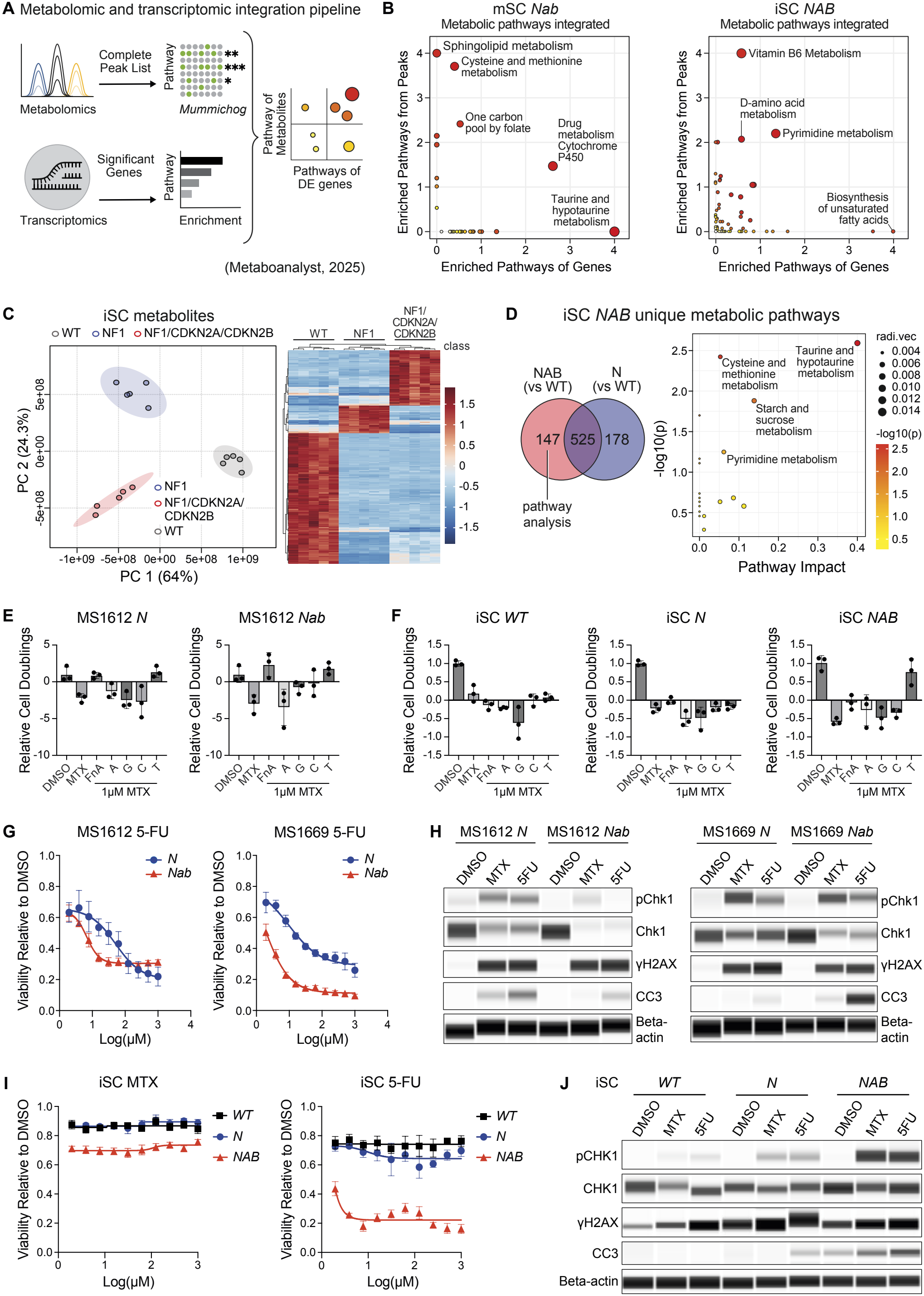
Integrated metabolomic and transcriptomic profiling reveals altered pyrimidine metabolism in murine and human ANNUBP preclinical models. **A)** Overview of metabolomic and transcriptomic integration pipeline used by MetaboAnalyst. **B)** Joint pathway analysis integrating RNA-seq and untargeted metabolomics. Each point represents a pathway; the x- and y-axes represent dimensionless −log10(P) pathway-enrichment scores derived from transcriptomic and metabolomic peak data, respectively. Point size and color reflect the combined pathway significance, with concordantly enriched pathways positioned toward the upper right. **C)** Untargeted metabolomic profiling of human iSCs. Left: Principal component analysis (PCA) score plot demonstrating distinct metabolic separation among *WT*, *N*, and *NAB* human iSCs (n = 5). Right: Hierarchically clustered heatmap displaying the top 250 differentially abundant metabolites across *WT*, *N*, and *NAB* human iSCs. **D)** Left: Venn diagram displaying overlapping and distinct differentially abundant metabolic features between *NAB* (*NAB* vs. *WT*, red) and *N* single-mutant (*N* vs. *WT*, blue) iSCs relative to wild-type controls. Right: Pathway enrichment analysis of the 147 *NAB*-unique metabolic features plotted by pathway impact score (x-axis) and statistical significance (-log_10_(*P*)), circle size corresponds to pathway impact score. **E)** Individual 10μM nucleoside (A,G,C,T) rescue of 1μM MTX treated primary mSC MS1612 performed in folic-acid depleted media (n = 3/condition). Relative cell doubling over 96h of each condition compared to DMSO control. 1μM Folinic acid (FnA) used as rescue positive control. **F)** Individual nucleoside rescue of human iSC *WT*, *N* and *NAB* performed as described in E. **G)** 12pt dose response curves following treatment of primary mSCs with 5-fluorouracil (5FU) in folic-acid depleted media relative to DMSO control (n = 3/dose). **H)** Representative digital WES lane views of DNA-damage proteins in primary mSCs following 24h exposure to DMSO, 10μM MTX, or 10μM 5FU. Phospho-CHK1 (ser345) = pCHK1, CC3 = cleaved caspase 3. **I)** 12pt dose response curves following treatment of human iSCs with MTX or 5FU in folic-acid depleted media relative to DMSO control (n = 3/dose). **J)** Representative digital WES lane views of DNA-damage proteins in human iSCs following 24h exposure to DMSO, 10μM MTX, or 10μM 5FU.

As nucleotide demand and pyrimidine metabolic pathways seem to be driving some sensitivity to inhibition of folate processing in our models, we performed a nucleoside rescue experiment under depleted folic acid and toxic methotrexate conditions (Figures 5E,F). mSCs treated with methotrexate were actively killed over the four-day treatment compared to DMSO control, and rescue with folinic acid could achieve a similar cell doubling rate compared to control (Figure 5E). Single addition of adenosine, guanosine, or cytidine did not prevent cell death or induce proliferation in methotrexate treated cells. Only the addition of thymidine could rescue cell growth in both *N* and *Nab* mSCs (Figure 5E). We repeated this experimental design in human iSCs and observed addition of thymidine rescued only *NAB* iSCs in folic-acid depleted media under toxic methotrexate conditions (Figure 5F). Under these reduced folic acid media conditions, we could induce methotrexate toxicity specifically in our human *NAB* iSCs, compared to other genotypes, which exhibited resistance to methotrexate in complete basal media (Figure 4G).

These experiments revealed the importance of thymidine as proliferation-limiting deoxynucleoside following loss of *CDKN2A/B*. As methotrexate inhibits multiple phases of folate metabolism (50,51), we treated our model cell lines with 5-fluorouracil (5-FU) as it specifically inhibits thymidylate synthase (TYMS) (52). TYMS is responsible for *de novo* pyrimidine synthesis by converting deoxyuridine monophosphate (dUMP) to deoxythymidine monophosphate/thymidylate (dTMP), a necessary precursor for DNA synthesis (52,53). Under folic acid depleted media conditions, *Nab* mSCs were selectively killed by 5-FU treatment compared to *N* mSCs (Figure 5G). 5-FU kills cells via direct inhibition of TYMS leading to dTMP starvation and by direct incorporation into RNA/DNA (52). To probe the mechanism for cell death in our 5-FU treated samples we performed western blotting for phosphorylated-CHK1 (pCHK1), γH2AX, and cleaved-caspase-3 (CC3) as markers for replication fork stalling, double stranded DNA breaks and apoptosis, respectively (Figure 5H). Treatment of two mSC donor cell lines with either MTX or 5-FU induced high γH2AX levels regardless of genotype. Levels of pCHK1 increased following MTX or 5-FU treatment in all cell lines except MS1612 *Nab*, which had near undetectable levels of total CHK1 (Figure 5H, left). Although the two *Nab*-deficient cell lines were selectively killed by 5-FU *in vitro* (Figure 5G), only our MS1669 mSC donor *Nab* cell robustly induced cleaved caspase-3 expression following 5-FU treatment, while being slightly detected in 5-FU treated *N* and *Nab* MS1612 cell lines.

We subjected human iSC cell lines to identical treatments of MTX or 5-FU as in mSCs in folic acid depleted media (Figure 5I). Under these conditions we observed selective killing of *NAB* iSCs with MTX, compared to other genotypes, but with only a maximum of ∼20% reduction of viability relative to DMSO (Figure 5I, left). Treatment of iSCs with 5-FU displayed selectivity towards *NAB* iSCs but with increased overall toxicity of >80% (Figure 5I, right). Western blotting showed selective activation of pCHK1 in *NAB* iSCs compared to *WT* or *N* iSCs when treated with MTX or 5-FU (Figure 5J). Induction of apoptosis was detected in *N* iSCs only when treated with 5-FU, whereas both MTX and 5-FU induced apoptosis in *NAB* iSCs at higher levels than in *N* iSCs (Figure 5J). These data suggest a mechanism by which environmental folic acid depletion and inhibition of *de novo* thymidylate synthesis by 5-FU treatment can initiate replication fork collapse, double stranded DNA damage and apoptosis in both murine and human ANNUBP-like cell line models.

Mirdametinib + methotrexate significantly extends survival of mSC ANNUBP-like tumors *in vivo*

To determine the efficacy of candidate single agent and combinatorial drug treatments of murine and human ANNUBP tumor-like models *in vivo*, we inoculated NRG mice subcutaneously with *Nab* mSC or *NAB* iSCs to initiate flank tumor formation. Our human *NAB* iSCs were unable to initiate flank tumors (data not shown), which could be due to their relatively low proliferation and variable ability to form soft agar colonies relative to *Nab* mSCs (Figures 1D & 4F). The absence of a supportive *NF1^+/−^* microenvironment may also prevent the initiation of tumor formation in these human *NAB* iSCs (40,54). *Nab* mSCs generated flank tumors at 100% penetrance and were randomly enrolled into treatment groups when tumors reached ∼250 mm^3^. Enrolled animals were continuously treated 3x/week I.P. with vehicle control, mirdametinib, navtemadlin, methotrexate, or the indicated two-drug combinations. Single agent treatment with mirdametinib or navtemadlin did not significantly extend survival over vehicle control (Figure 6A). Single agent methotrexate treatment did reach statistical significance in survival improvement (Figure 6B). Combination treatment of mirdametinib + navtemadlin yielded one long-term survivor but did not improve survival overall (Figure 6A). Both vehicle control and single-agent mirdametinib treatment arms are shared across figures 6A and 6B. The most promising combination, mirdametinib + methotrexate, significantly improved survival (*P* = 0.0008) with a >2-fold increase in median survival over vehicle control (Figure 6B). This combination treatment was tolerated by all but the longest surviving animal whose tumor was <1000 mm^3^ at the time of sacrifice due to non-ambulatory presentation (Supplementary Figure 7). These *in vivo* data demonstrate that disruption of folate metabolism combined with MEK inhibition can dramatically extend survival of a highly proliferative mSC ANNUBP model.

**Figure 6:**
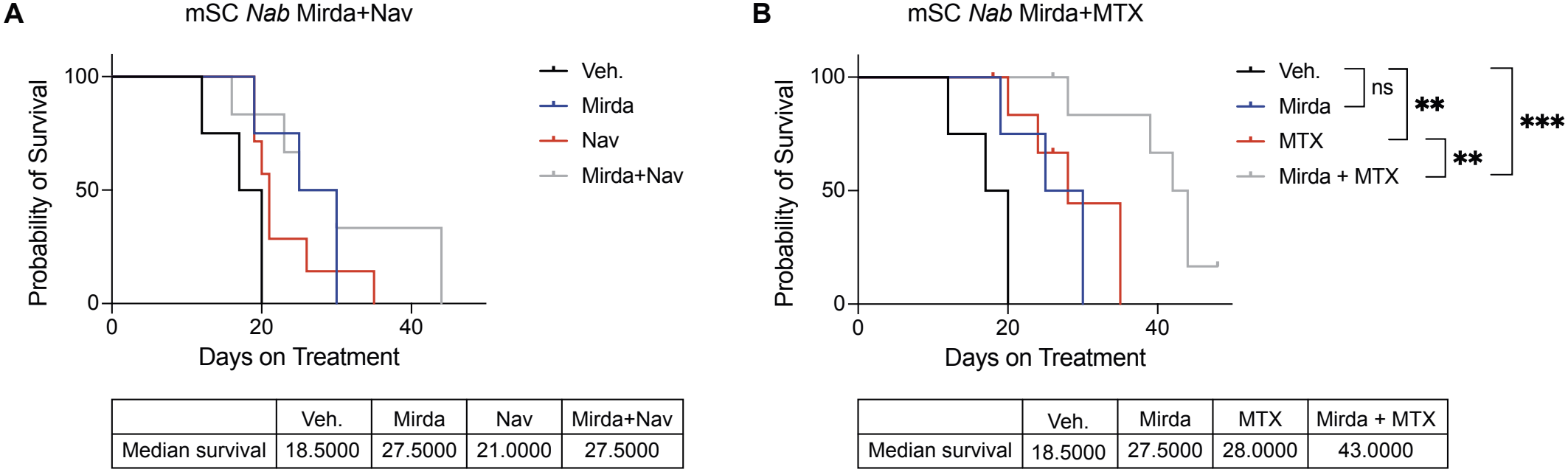
Combined mirdametinib and methotrexate therapy significantly prolongs survival in *Nab* mSC tumors. **A)** Kaplan-Meier survival curves of NRG mice bearing subcutaneous mSC *Nab* flank tumors treated with vehicle (n=4), mirdametinib (n=4), navtemadlin (n=7), or combined mirdametinib and navtemadlin (n=6). **B)** Kaplan-Meier survival analysis of mSC *Nab* tumor-bearing NRG mice treated with vehicle (n=4), mirdametinib (n=4), methotrexate (n=7), or combined mirdametinib and methotrexate (n=7). Statistical significance determined by log-rank (Mantel-Cox) test (ns, not significant; ** *P* < 0.01; *** *P* < 0.001).

## DISCUSSION

ANNUBPs represent a critical premalignant state in NF1, serving as the likely usual precursor to high-grade MPNST formation. Despite the high risk of malignant conversion associated with *CDKN2A/B* co-deletion in *NF1*-null neurofibromas, the lack of scalable, immunocompetent models has not yielded ANNUBP-specific therapeutic strategies. In this study, we established an immunocompetent syngeneic murine model alongside a human iPSC-derived Schwann cell system to describe oncogenic transformation and therapeutic vulnerabilities of ANNUBPs. Across our *NF1*-deficient mouse and human models, *CDKN2A/B* loss induces a conserved, targetable disruption in nucleotide metabolism centered on *de novo* thymidylate synthesis, alongside sensitivity to p53 activation via MDM2 inhibition. Furthermore, we demonstrate that combining MEK inhibition with either MDM2 inhibition or antifolate therapy drives potent cytotoxicity *in vitro* and extends survival *in vivo*. These findings establish a scalable cross-species platform for ANNUBP drug discovery and provide a compelling rationale for combination therapies to prevent malignant transformation.

Historically, preclinical investigation of peripheral nerve sheath tumors has relied either on complex, multi-allele genetically engineered mouse models (GEMMs) with long latency periods or on established MPNST cell lines derived from late-stage, highly mutated sarcomas (55). By breeding a conditional *Rosa26-LSL-Cas9-eGFP* allele into existing *Dhh-Cre; Nf1^flx/-^* derived Schwann cells, our model balances longer initial breeding time with the successful establishment of several independent early-passage donor cell lines that can be readily cryopreserved and genetically manipulated. A notable feature of our primary murine *Nf1*-deficient Schwann cell platform was its propensity for spontaneous immortalization upon extended passaging *in vitro* prior to secondary CRISPR editing. While this capacity for continuous propagation enabled efficient CRISPR-Cas9 multiplex knockout without requiring viral oncogene transduction (such as hTERT or SV40 Large T), spontaneous immortalization may change the phenotype of the cells and so we limited analyses to early passage mSCs. The syngeneic murine platform was compared against human iPSC-derived Schwann cells with targeted *NF1* and *CDKN2A/B* knockouts. Co-deletion of *CDKN2A/B* in human *NF1*-deficient iSCs reproduced the core phenotypic features observed in primary murine *Nab* Schwann cells, including heightened proliferation, enhanced migratory capacity, and anchorage-independent colony formation.

A key strength of this study is the cross-species comparison between syngeneic murine and human iPSC-derived Schwann cells. However, the species-specific differences in cell behaviors present specific limitations. Our experimental design specifically evaluated the functional transition from *NF1*-null (*N*) single-knockout baseline cells to *NF1 + CDKN2A/B* double-knockout (*NAB)* lines in both species. We currently lack an *NF1* heterozygous baseline model in either species. Moreover, wild-type *Nf1* control cells in the murine system could not be isolated and expanded. Previous work utilizing embryonic day 12.5 murine Schwann cells described increased angiogenic and invasive properties of *Nf1^−/−^* mSCs relative to *Nf1^+/−^* and *Nf1^+/+^* mSCs, and an induction of hyperplastic phenotype in *Nf1^−/−^*, but not *Nf1^+/−^* or *Nf1^+/+^* mSCs due to elevated intracellular cyclic AMP following treatment with forskolin (56). Building upon these historical data, *Nab* mSCs exhibited increased proliferation and migration relative to *N* mSCs and presumably *Nf1* wild-type and heterozygous mSCs, demonstrating a further stepwise progression toward transformation. The presence of forskolin in mSC media may have aided in the isolation and propagation of *N* mSCs from peripheral nerves, while failing to induce proliferation in *Nf1^+/−^* or *Nf1^+/+^* mSCs, consistent with previous findings (56). Given that human PNFs and subsequent ANNUBPs develop within an *NF1^+/−^* microenvironment, incorporating *NF1^+/−^* human iSC or mSC in future studies will be necessary to fully resolve gene-dosage effects, baseline metabolic flux, and microenvironmental signaling crosstalk.

Mechanistically, our genetic targeting strategy was designed to recapitulate simultaneous loss of function of both *CDKN2A* and *CDKN2B* loci which characterize human ANNUBP lesions. Previous work has shown loss of one or both alleles of p19arf in *Nf1*-null periostin lineage Schwann cells or complete loss of both p16Ink4a and p19Arf in *Nf1*-null desert hedgehog lineage Schwann cells is sufficient to form ANNUBP-like tumors in mice (15,16). This study is limited in that it does not differentiate between the specific, independent functional contributions of *CDKN2A* loss versus *CDKN2B* loss. Furthermore, within the *CDKN2A* locus itself, our approach does not isolate the individual roles of p16INK4A versus p14ARF in humans or p19Arf in mice. Given that p16INK4A and p14/p19ARF regulate distinct tumor suppressor pathways and senescence barriers, precision gene knockout studies will be necessary to dissect whether p16INK4A or p14/p19ARF loss serves as the primary driver of senescence bypass, enhanced migration, increased proliferation, and metabolic rewiring in our model of ANNUBPs.

Transcriptomic profiling revealed that *CDKN2A/B* loss induces extensive cellular reprogramming, characterized by the downregulation of mature Schwann cell structural markers such as Periostin (*POSTN*) and the concurrent upregulation of hyperactive RAS feedback regulators (*DUSP4*, *DUSP6*, *FGF5*), pro-survival factors (*BCL2L1*), and matrix remodeling enzymes (*MMP15*). Intriguingly, our multi-omic analyses of primary mSC uncovered a transcriptional divergence between *in vitro* monocultures and *in vivo* allograft tumors. Under standard culture conditions, both murine and human co-deleted *Nab/NAB* cells suppressed canonical E2F and MYC cell-cycle targets. In contrast, *in vivo* syngeneic allografts displayed robust reactivation of E2F and MYC programs, accompanied by upregulation of immune-modulatory factors such as *Fgl1*, and altered MHC-II expression. This *in vitro* versus *in vivo* shift underscores the critical role of microenvironmental signals in driving full oncogenic potential and highlights the necessity of *in vivo* and immunocompetent models when evaluating premalignant biology and drug efficacy.

A central finding of this study is the identification of a species-conserved metabolic dependency induced by *CDKN2A/B* deletion. Joint transcriptomic and untargeted metabolomic analysis across murine and human cells revealed alterations in one-carbon pool by folate and pyrimidine metabolic networks. *CDKN2A/B*-deficient cells may exhibit heightened demand for nucleotide precursors to sustain rapid turnover. Single-nucleoside rescue experiments under folic acid-depleted conditions demonstrated that while purines (adenosine, guanosine) and the pyrimidine cytidine failed to restore growth, thymidine supplementation alone fully rescued cells from methotrexate toxicity. This identified a specific metabolic bottleneck at *de novo* thymidylate synthesis, controlled by thymidylate synthase (TYMS) converting dUMP to dTMP. Direct inhibition of TYMS with 5-FU induced selective, dTMP starvation-mediated cytotoxicity in *Nab*/*NAB* cells, triggering replication fork stalling, double-strand DNA breaks, and apoptosis. These results demonstrate that *CDKN2A/B* loss exposes a metabolic vulnerability in nucleotide biosynthesis that can be pharmacologically exploited. Although *CDKN2A* has been studied primarily as a regulator of the CDK4/6-RB cell-cycle checkpoint, its broader role in rewiring cellular metabolism remains comparatively understudied. Emerging studies indicate that p16/*CDKN2A* loss actively promotes nucleotide biosynthesis through mTORC1 signaling and creates dependencies across purine and one-carbon metabolic pathways (57,58), and its deletion can result in altered lipid remodeling and changes to NAD+ homeostasis (59,60).

From a translational perspective, single-agent therapies often prove insufficient due to adaptive resistance or narrow therapeutic windows. In our targeted screening, MDM2 inhibition with navtemadlin demonstrated genotype-selective killing of *CDKN2A/B*-deficient cells by restoring p53-dependent apoptotic pathways. When combined with the MEK inhibitor mirdametinib, navtemadlin produced remarkable synergistic cytotoxicity, however, prolonged exposure to MDM2i could provide selective pressure to lose *TP53* gene function, promoting further transformation in ANNUBP cells or other cell types in the body (61–63). Combining MEK inhibition with MTX yielded only modest synergistic effects *in vitro* which may be due to decreased proliferation in response to MEKi where the effect of MTX is lessened due to decrease in nucleotide demand. *In vivo* evaluation using our *Nab* mSC model confirmed that mirdametinib + MTX combination significantly suppressed tumor growth and extended survival compared to monotherapies. While antifolates and MEK inhibitors target distinct metabolic and signaling nodes, potential pathway crosstalk must be carefully managed to optimize dosing schedules and prevent toxicities. Nevertheless, the pronounced efficacy of combining MEK inhibition with pyrimidine depletion highlights a potential therapeutic approach for intercepting ANNUBPs prior to malignant conversion.

Our murine *Nab* mSC platform yielded robust *in vivo* therapeutic validation in subcutaneous flank tumors generated in immunodeficient NRG animals, while maintaining comparability with our previously established *in vivo* efficacy benchmarks (30). Although orthotopic sciatic nerve implantation models the native *Nf1^+/−^* nerve microenvironment, breeding sufficiently large cohorts of genotype-matched immunocompetent recipients (Figure 1A) for multi-arm pharmacological testing was prohibitive. The subcutaneous NRG model provided a standardized platform for high-throughput, longitudinal caliper-based quantification of tumor growth kinetics across treatment arms. Moving forward, validating lead candidates in immunocompetent orthotopic sciatic nerve models will be essential to capture the contributions of the native nerve microenvironment.

Our human iPSC-derived ANNUBP (iSC *NAB*) findings are currently restricted to *in vitro* evaluation. Although human iSC *NAB* cells successfully recapitulated conserved nucleotide metabolic dependencies and combination drug sensitivities *in vitro*, the lack of human *in vivo* ANNUBP model data represents an important limitation. Other researchers have successfully generated iPSC-derived *NF1*-deficient neurofibromaspheres that required complete loss of *CDKN2A* (p14ARF/p16INK4A) to enable tumor formation in immune-deficient recipient animals (14). This differentiation protocol includes PNF-derived fibroblasts (*NF1^+/−^)* which could be critical in contributing to tumor formation alongside a 3D-culture platform (14). Generating additional ANNUBP models from various iPSC donor backgrounds could reveal differential drug sensitivities and oncogenic potential. Translating our human iSC model *in vivo* through orthotopic xenografting into immunocompromised rodents with additional iPSC-derived microenvironmental cell types or human ANNUBP patient-derived samples will be a critical next step to validate human tumor-stroma interactions, pharmacokinetics, and the *in vivo* effectiveness of MEK and antifolate/MDM2 inhibitor combinations in human premalignant tissue.

Several considerations will be important for translating these findings to the clinic. First, although human iSCs exhibited relative resistance to methotrexate in complete, nutrient-replete media *in vitro*, reducing extracellular folic acid levels induced some sensitivity. This indicates that local tissue nutrient availability and dietary folate status in patients may influence the therapeutic efficacy of antifolates and TYMS inhibitors. Previous work modulating folic acid levels in a mouse model of neurofibromas showed no effect on the number of neurofibromas generated (64), however, changing folic acid levels in ANNUBP-bearing animals during drug treatment should be further explored. Second, while our immunocompetent syngeneic model captures tumor-microenvironment interactions, incorporating patient-derived tumor organoid-like models, that retain intact stromal microenvironments, may allow for the optimization of dosage regimens and precise identification of drug-sensitive cell populations. Future work should also explore whether intermittent pulse-dosing of antifolates or TYMS inhibitors can minimize systemic toxicity while maintaining long-term suppression of premalignant neurofibroma clones.

In conclusion, this study establishes a scalable cross-species platform that combines functional genomics, metabolomics, and pharmacological screening in ANNUBPs. By linking *CDKN2A/B* loss to a therapeutic vulnerability involving p53 induction and *de novo* thymidylate dependence, we provide a rationale for deploying MEK-anchored combination therapies in concerning, inoperable ANNUBPs. These strategies offer a practical translational roadmap to halt premalignant progression and prevent the emergence of MPNSTs in NF1 patients.

## AUTHORS’ CONTRIBUTIONS

**G. Draper:** Study design, data generation, analysis, investigation, validation, visualization, project management, writing original draft. **D. Panken:** iPSC investigation, validation. **A. Larsson:** Drug study investigation, analysis. **T. Gatesman:** Metabolomic investigation, analysis, resources. **C. Stehn:** Bioinformatics investigation, analysis. **S. Detuncq:** Murine Schwann cell investigation. **W. Hudson:** Animal husbandry. **Z. Seeman:** Surgical assistance. **S. Agnihotri:** Metabolomic investigation conceptualization, data curation, resources. **K. Williams:** Project conceptualization, drug study analysis. **N. Ratner:** Project conceptualization, funding acquisition, resources. **D. Largaespada:** Project conceptualization, funding acquisition, project administration, writing review and editing.

## ACKNOWLEDGEMENTS

This work was funded in part by grants from the American Cancer Society Research Professor Award (#123939) to D.A.L. and National Institute of Neurological Disorders and Stroke (R01NS115438 and R01NS086219 to D.A.L. and N.R.), the Stem Cell Biology Training Program (T32 GM113846 to G.M.D.), the Pre-Clinical Research Award Neurofibromatosis Research Initiative (NFRI) through Boston Children’s Hospital (GENFD0001769008 to D.A.L.), and the Drug Discovery Initiative Award and Synodos for NF1 Award from the Children’s Tumor Foundation to D.A.L. This work was supported in part by National Cancer Institute P30CA77598 utilizing the Masonic Cancer Center, University of Minnesota Flow Cytometry shared resource with the help of cell sorting technical scientist Rashi Arora. Google Gemini was utilized solely to enhance the clarity of portions of the discussion section during manuscript preparation.

