## Supplementary Figures 1-7 for "Targeting MDM2 and Thymidylate Synthesis Suppresses Neurofibromatosis Type 1 Premalignant Peripheral Nerve Sheath Tumors in Human and Murine Preclinical Models"

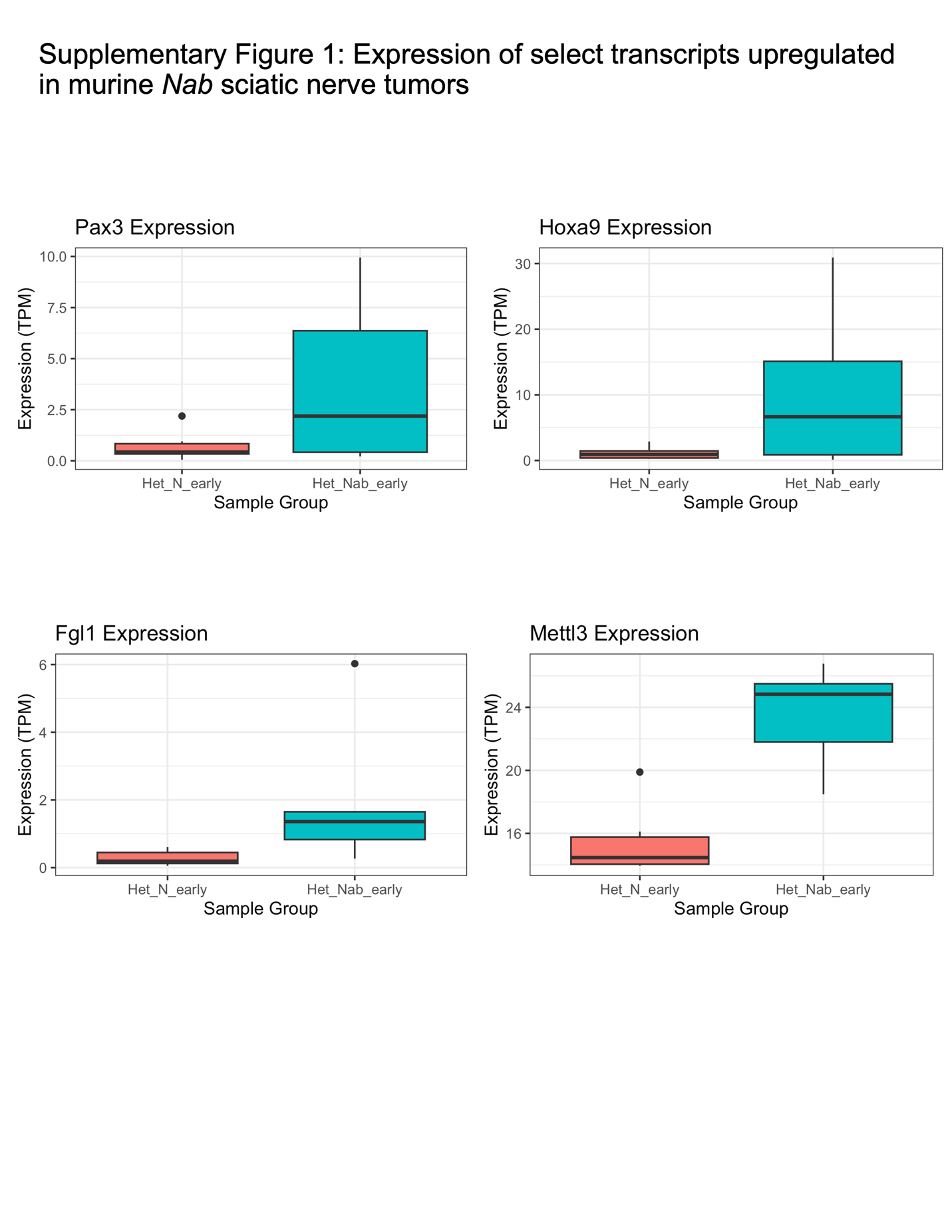
**Supplementary Figure 1:** Box plots showing transcript expression levels measured in transcripts per million (TPM) across *Nf1*-mutant and *Nab*-mutant mSCs. Center lines represent medians, box limits indicate interquartile ranges, and whiskers denote minimum and maximum values.

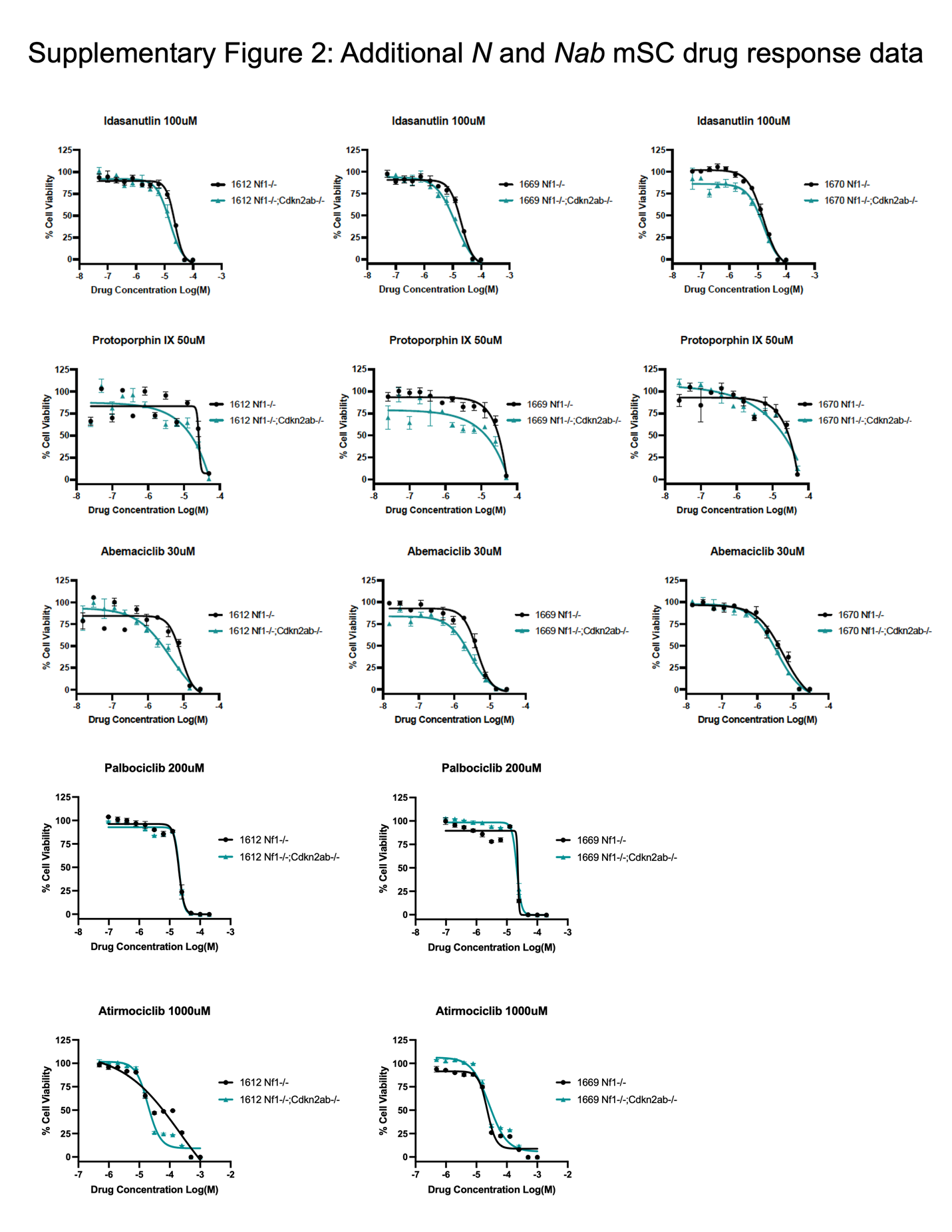

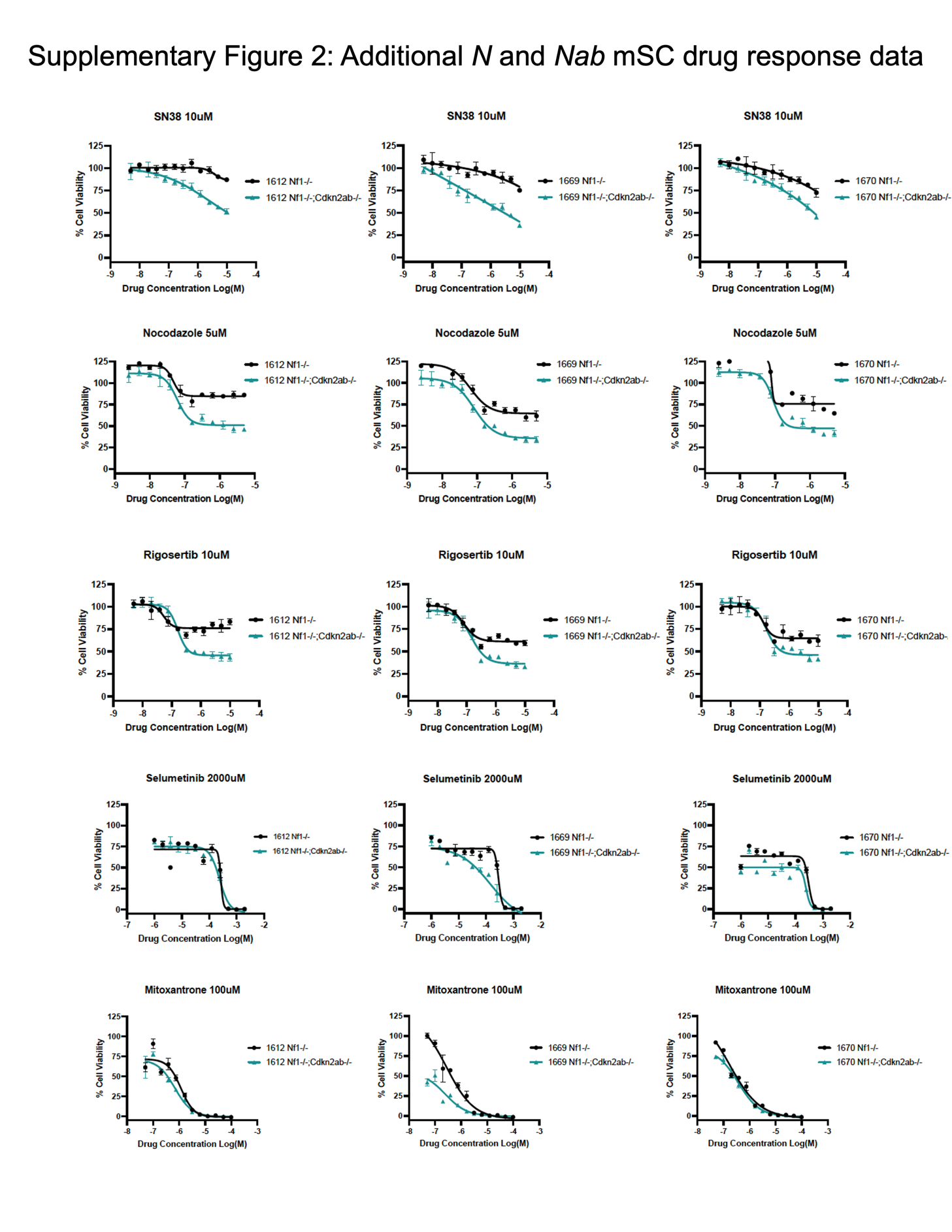

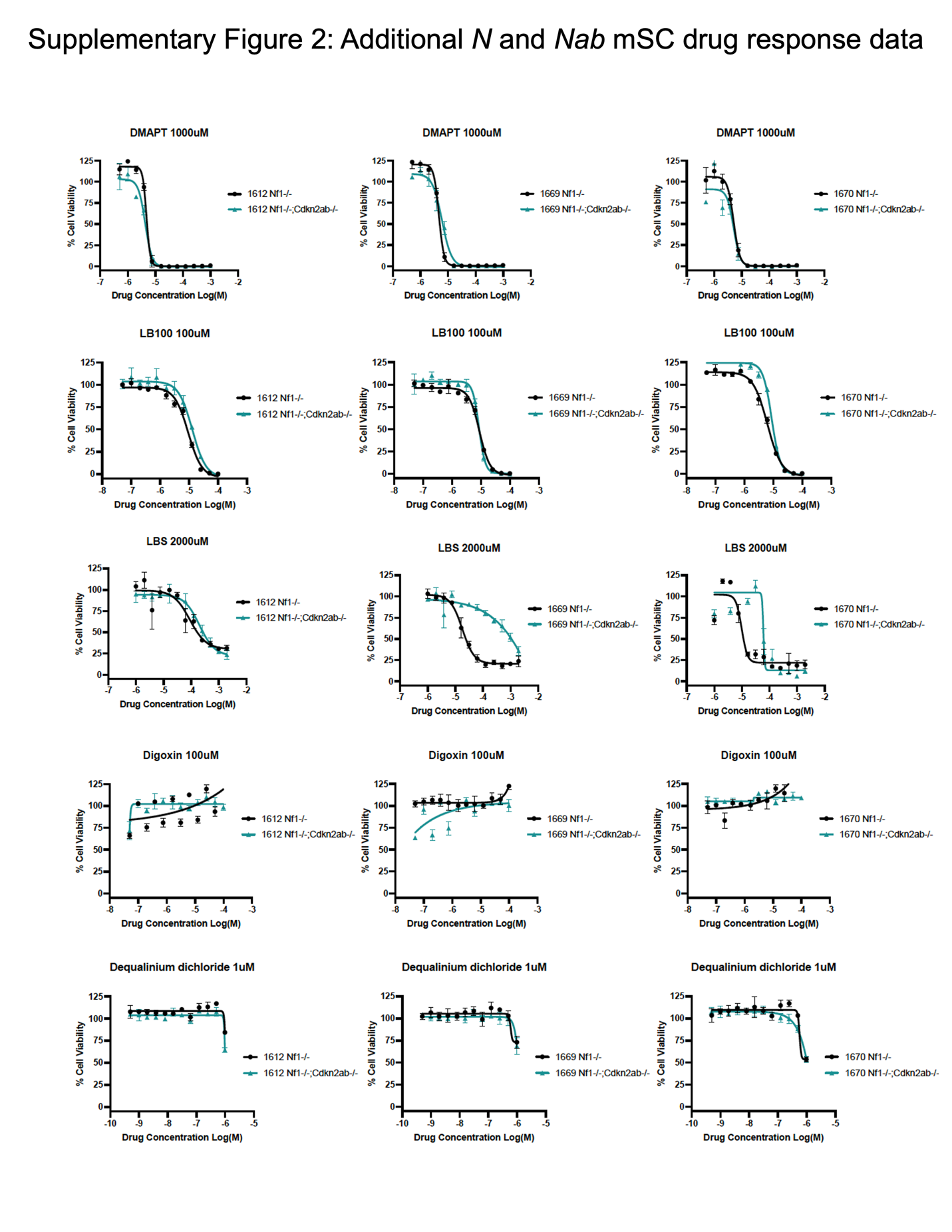
**Supplementary Figure 2:** Additional candidate 12-point drug responses tested in at least two primary murine Schwann cell donor *N* and *Nab* derivatives. Assays were run in triplicate with the mean ± SD plotted.

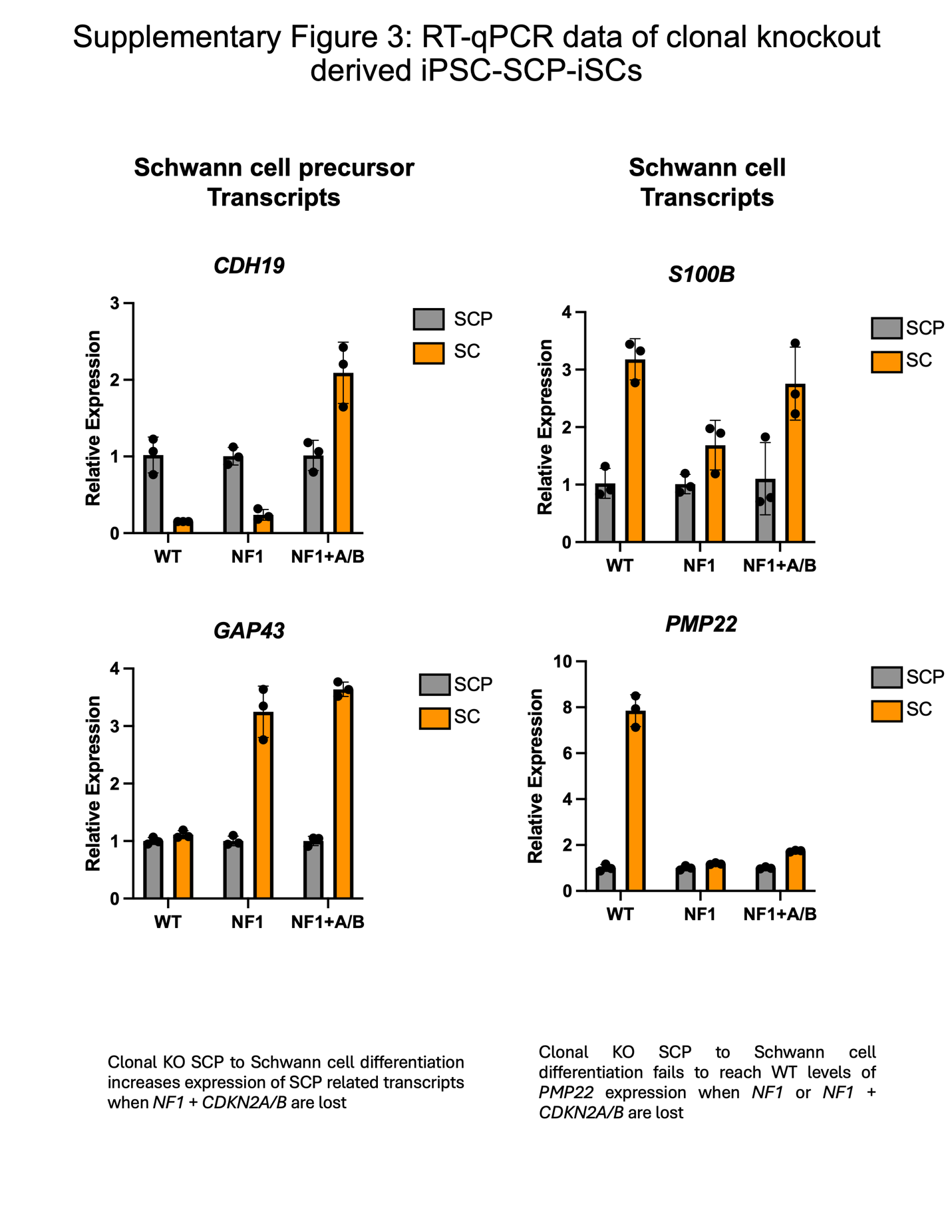

**Supplementary Figure 3:** Left, iPSC gene knockout clones differentiated to SCP and iSC display increased expression of SCP-related transcripts when *NF1 + CDKN2A/B* are lost. Right, iPSC gene knockout clones differentiated to iSC fail to increase *PMP22* Schwann cell related transcript when *NF1* or *NF1 + CDKN2A/B* are lost.

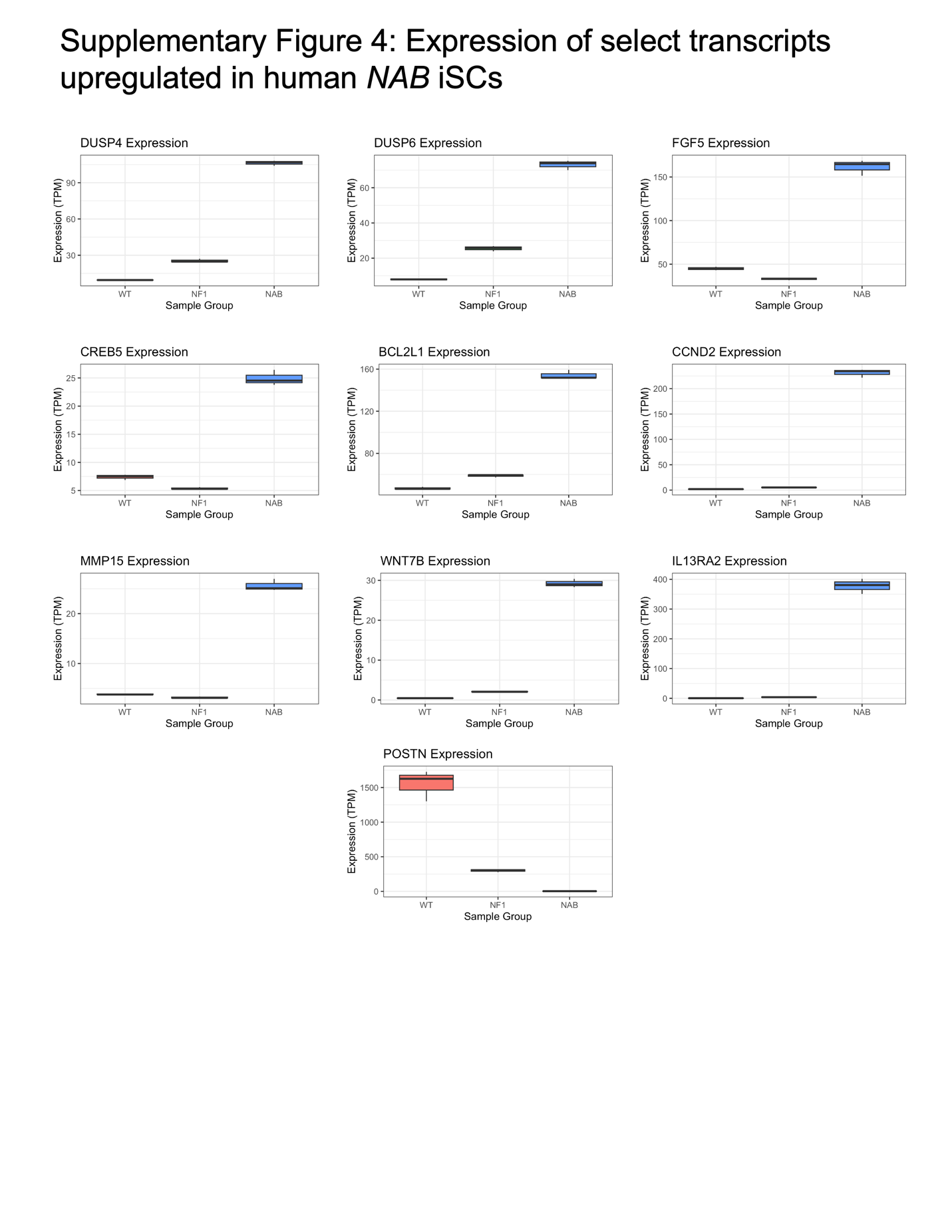

**Supplementary Figure 4:** Box plots showing transcript expression levels measured in transcripts per million (TPM) across wild-type (WT), *NF1*-mutant (*NF1*), and *NAB*-mutant (*NAB*) human iSCs. Center lines represent medians, box limits indicate interquartile ranges, and whiskers denote minimum and maximum values.

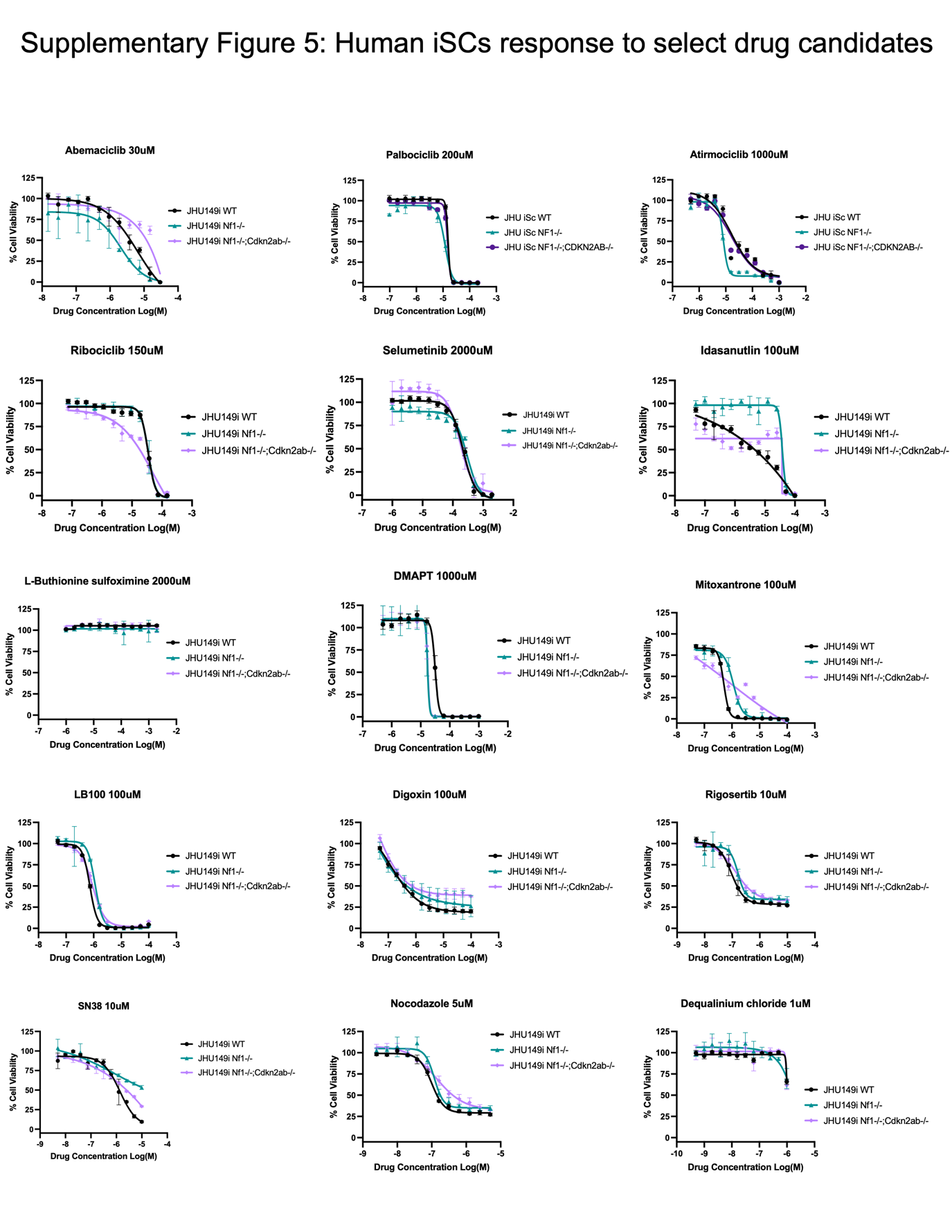
**Supplementary Figure 5:** Additional candidate 12-point drug responses in human JHU149i iPSC-derived Schwann cell wild-type, *N* and *NAB* derivatives. Assays were run in triplicate with the mean ± SD plotted.

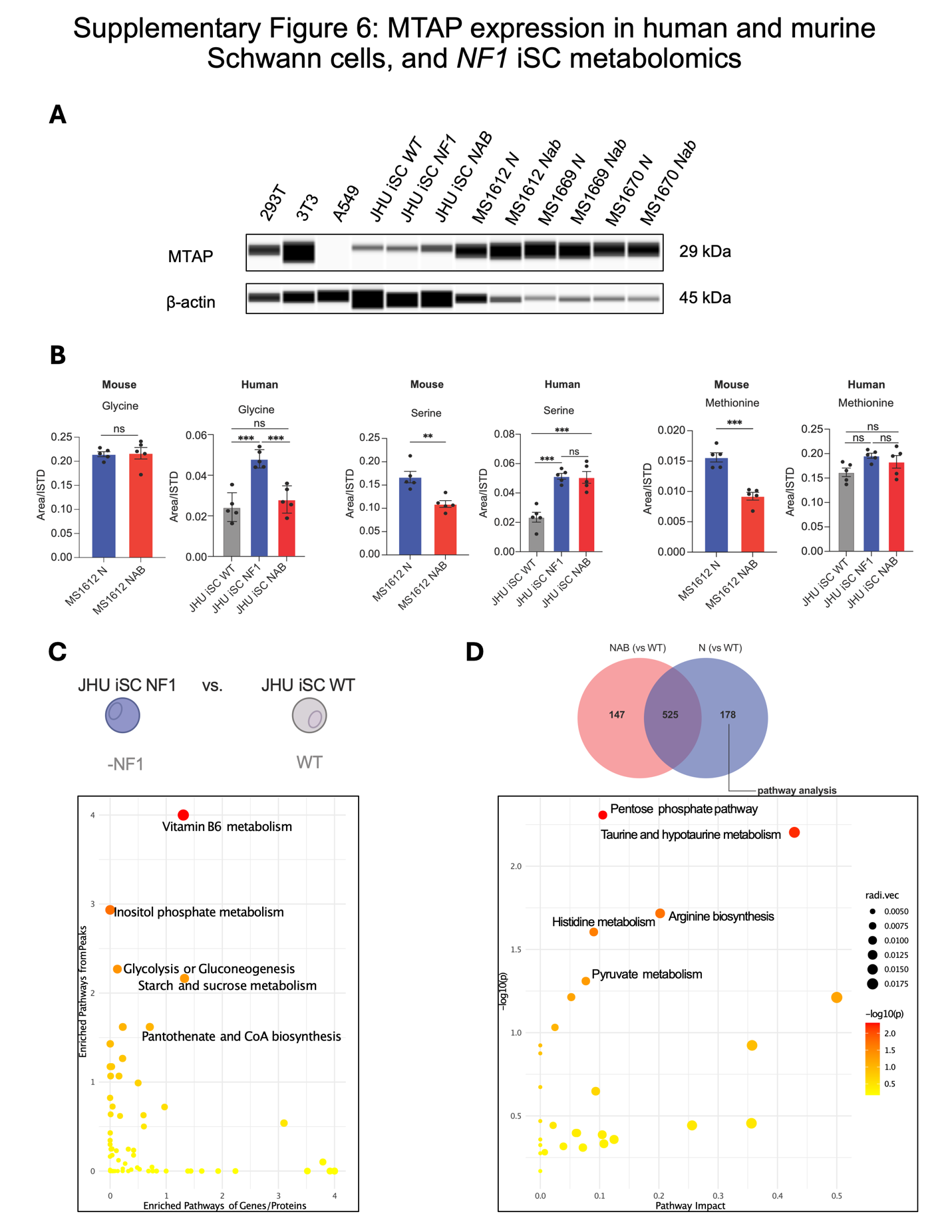

**Supplementary Figure 6: A)** Representative digital western blot image of MTAP expression in human iSCs and several murine Schwann cell donors. HEK293T and NIH3T3 cells used as positive controls, lung adenocarcinoma cell line A549 used as negative control. **B)** Metabolite quantification of glycine, serine, and methionine levels in basal state human and murine Schwann cells demonstrating varied metabolite levels across species and genotypes. **C)** Integrated RNAseq and metabolite analysis through Metaboanalyst comparing *NF1* deficient iSCs to wild-type iSC. **D)** Metabolic pathway enrichment analysis comparing *NF1* iSCs to wild-type iSC.

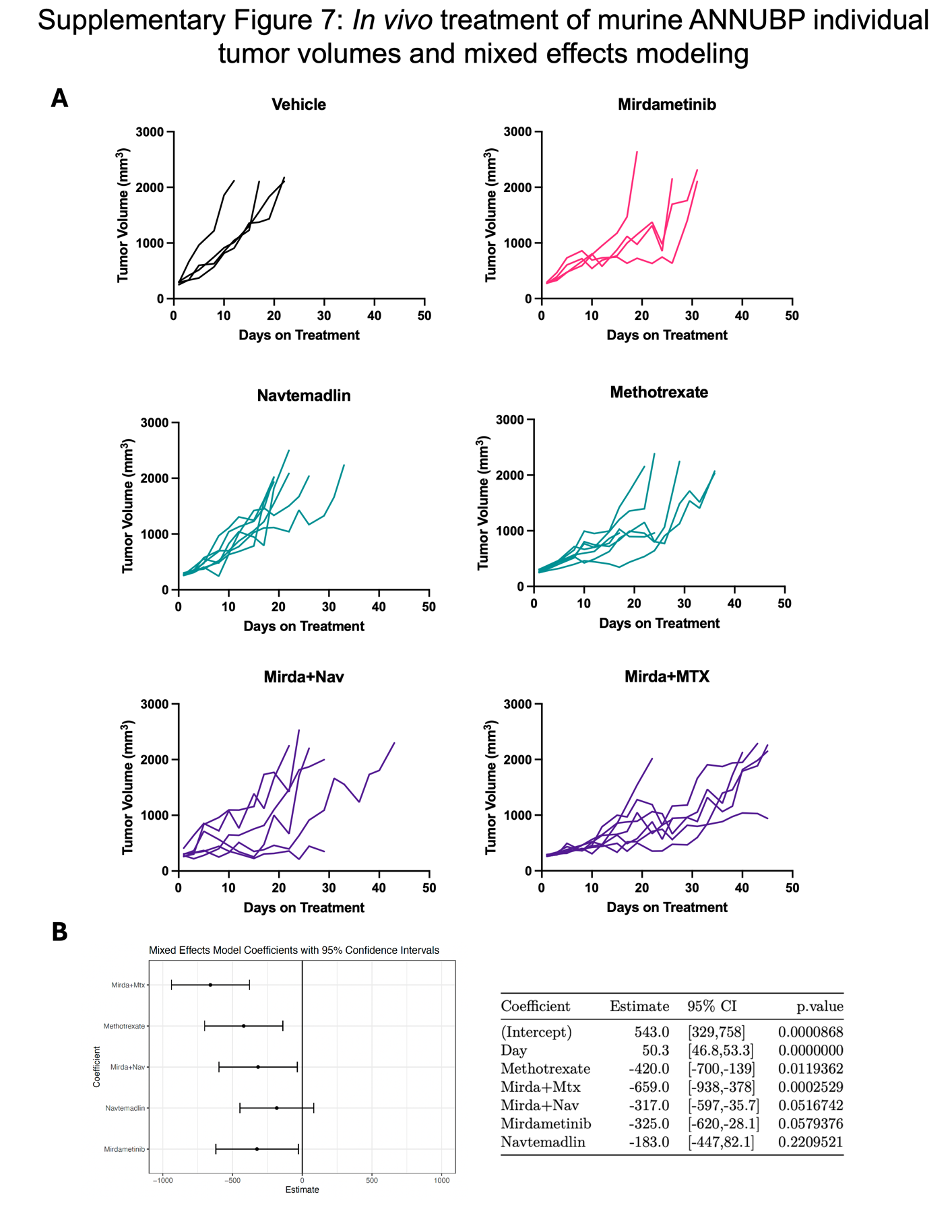
**Supplementary Figure 7: A)** Individual subcutaneous flank tumor volumes measured via caliper for indicated treatments. **B)** Results of mixed effects modeling of treated tumor groups.

| Supplementary Table 1 |  |  |  |
| --- | --- | --- | --- |
| **Antibody Target** | **Vendor (cat number)** | **Dilution** | **Technique** |
| Neurofibromin | CST14623 | 1:1000 | western blot |
| Cas9 | CST14697 | 1:1000 | western blot |
| Beta actin | CST8457 | 1:5000 | western blot |
| p16ink4a | CST29271 | 1:1000 | western blot |
| p16INK4A | CST80772 | 1:1000 | western blot |
| p19arf | CST77184 | 1:1000 | western blot |
| p14ARF | CST74560 | 1:1000 | western blot |
| p15ink4b | CST36303 | 1:1000 | western blot |
| p15INK4B | CST36303 | 1:1000 | western blot |
| Anti-rabbit IgG HRP-linked | CST7074 | 1:5000 | western blot |
| MHC-II | Invitrogen 14-5321-81 | Histowiz pre-optimized | IHC |
| H3K27me3 | CST9733 | Histowiz pre-optimized | IHC |
| iNOS | CST13120 | Histowiz pre-optimized | IHC |
| CD206 | ab64693 | Histowiz pre-optimized | IHC |
| CD4 | ab183685 | Histowiz pre-optimized | IHC |
| CD8 | CST98941 | Histowiz pre-optimized | IHC |
| PD1 | Abcam ab214421 | Histowiz pre-optimized | IHC |
| CD31 | CST77699 | Histowiz pre-optimized | IHC |
| NK1.1 | CST39197 | Histowiz pre-optimized | IHC |
| p-ERK | CST4370 | 1:1000 | western blot |
| Total-ERK | CST4695 | 1:1000 | western blot |
| p21 | CST37543 | 1:1000 | western blot |
| p53 | CST2524 | 1:1000 | western blot |
| Cleaved Caspase-3 | CST9664 | 1:1000 | western blot |
| GAPDH | CST14C10 | 1:5000 | western blot |
| DAPI | Invitrogen P36966 | 1.0µg/mL | Immunofluorescence |
| S100β | Abcam EP1576Y | 1:1000 | Immunofluorescence |
| Goat anti-Rabbit IgG-AF488 | Abcam ab150077 | 1:1000 | Immunofluorescence |
| phospho-CHK1 | CST2348 | 1:1000 | western blot |
| total-CHK1 | CST2360 | 1:1000 | western blot |
| γH2AX | CST9718 | 1:1000 | western blot |
| **Loci** | **Forward Primer** | **Reverse Primer** | **Technique** |
| *Cdkn2a* | AACAGCGGAGCTTCGTACAT | TCTTGATGTCCCCGCTCTTG | CRISPR indel PCR |
| *Cdkn2b* | AGCTGGGAATGTAAGGAGGG | GATACCTCGCAATGTCACGG | CRISPR indel PCR |
| *NF1* | GCTCTGTTTCTGTGAGTCATCA | GTAGGCCACAAAAGCTCTATGA | CRISPR indel PCR |
| *CDKN2A* | CTTTGCTATTTTGCCCGTGCC | TCTGTGCTGGAAAATGAATGCTC | CRISPR indel PCR |
| *CDKN2B* | AGACCTGAACACCTCTGCAC | GCTCCTCCTTCCTGTGAGTC | CRISPR indel PCR |
| *ACTB* | CACAGGGGAGGTGATAGCAT | CTCAAGTTGGGGGACAAAAA | qRT-PCR |
| *GAP43* | GGCCGCAACCAAAATTCAGG | CGGCAGTAGTGGTGCCTTC | qRT-PCR |
| *SOX10* | CCTCACAGATCGCCTACACC | CATATAGGAGAAGGCCGAGTAGA | qRT-PCR |
| *MPZ* | AAGTGCCAACTAGGTACGGG | CATAGCACTGAGCCTCCTCT | qRT-PCR |
| *CDH19* | ACAAGCGTCTGTAACTCTGGG | AGCAAACTTCGTGTTGGACA | qRT-PCR |
| *PLP1* | ACCTATGCCCTGACCGTTG | TGCTGGGGAAGGCAATAGACT | qRT-PCR |
| *S100β* | GACCCTCATCAACGTGTTCCA | CCACAAGCACCACATACTCCT | qRT-PCR |
| *PMP22* | GATCCTGTCGATCATCTTCAGC | AGCACTCATCACGCACAGAC | qRT-PCR |
| **Loci** | **CRISPR gRNA sequence** | **Target Exon** | **Technique** |
| *Cdkn2a* | ACUUUUCAGGUGAUGAUGAU | 2 | CRISPR Knockout |
| *Cdkn2b* | UUCCCCUCAGGUCAUGAUGA | 2 | CRISPR Knockout |
| *NF1* | AGUCAGUACUGAGCACAACA | 2 | CRISPR Knockout |
| *CDKN2A* | GAUGGGCAGCGCCCGAGUGG | 2 | CRISPR Knockout |
| *CDKN2B* | GUGGCAGGGUCUGCGCAGUU | 1 | CRISPR Knockout |
